# Microbial synthesis of process-advantaged oligomeric nylon precursors

**DOI:** 10.64898/2026.12.01.770590

**Authors:** Liangyu Qian, Jeremy Tang, Ruijie Zhu, Nikolas Capra, Delyana Vasileva, Dana L. Carper, Jerry M. Parks, Jose P. Faria, Vilmos Kertesz, Arvind Ramanathan, Christopher S. Henry, Richard J. Giannone, John F. Cahill, Serena H. Chen, Joshua K. Michener

## Abstract

Polyamides, also known as nylons, are important polymers with broad industrial applications. Preassembled amide diads are promising precursors that outperform conventional nylon salts for synthesis of high-molecular-weight polyamides. Biological production of these amide diads could provide a more sustainable and simplified route by coupling monomer synthesis with amide-bond formation. However, direct intracellular production remains limited by the low activity of amide synthetases toward non-native substrates and the lack of an engineered microorganism that simultaneously produces both monomers and couples their biosynthesis with *in vivo* ligation. Here, we integrate enzyme engineering with metabolic engineering to enable *in vivo* oligoamide synthesis. Through homolog diversity screening, site-saturation mutagenesis, and high-throughput screening, we identified and engineered amide synthetases with improved activity and altered selectivity for synthesizing diad precursors of Nylon-6,6 and Nylon-5,5 from adipate and hexamethylenediamine, and from glutarate and cadaverine, respectively. In parallel, we engineered a *Pseudomonas putida* strain capable of producing both Nylon-5,5 monomers, cadaverine and glutarate, from L-lysine. Heterologous expression of an engineered amide synthetase enabled intracellular synthesis of the Nylon-5,5 diad directly from L-lysine in this strain. Together, this work establishes an integrated enzyme and metabolic engineering strategy for microbial oligoamide synthesis and provides a foundation for sustainable production of bioadvantaged nylon precursors from renewable feedstocks.

## Introduction

Polyamides, also known as Nylons, are an important class of synthetic polymers widely used for their exceptional mechanical strength, thermal stability, and chemical resistance. Nylon-6,6 (hereafter ‘PA66’), synthesized from adipic acid and hexamethylenediamine, is one of the most commercially important polyamides. While most Nylon is synthesized from petrochemical-derived precursors, microbial fermentation provides a renewable route. Biological production of nylon precursors has been demonstrated using metabolically engineered microorganisms, including *Escherichia coli*, *Corynebacterium glutamicum* and *Pseudomonas putida*. These efforts have enabled the conversion of commercially available feedstocks and renewable carbon sources into dicarboxylic acids, including adipate^1–3^ and glutarate^4,5^; diamines, such as putrescine^6^ and cadaverine^5^; and lactams, including butyrolactam^7^ and valerolactam^8–10^. Incorporating these bio-derived monomers has also expanded access to polyamides with distinct material properties. For example, PA56, derived from adipic acid and cadaverine, exhibits excellent thermal and mechanical properties along with high moisture absorption and good dyeability^11^; and PA55, composed of glutarate and cadaverine, has been reported to exhibit a high melting temperature and excellent thermal stability^12^.

Conventional condensation polyamide biosynthesis relies on the separate fermentations to produce dicarboxylic acids and diamines, followed by multistep downstream processing such as purification, pH adjustment, and crystallization to generate nylon salts prior to polymerization^13,14^. However, recent studies have shown that preassembled amide diads are better precursors than traditional nylon salts for synthesizing high-molecular-weight polyamides^15,16^. Coupling the production of both monomers with their subsequent ligation into zwitterionic diads within a single engineered microorganism could simplify multistage recovery and reduce the need for pH-adjusting reagents associated with separate neutralization of acidic and basic monomers (Figure 1A). Despite the advances in microbial monomer production, previous studies have focused on the production of individual monomers, whereas the direct biological production of amide diad precursors remains unexplored. Establishing such a route requires an amide-bond-forming enzyme that can be functionally expressed in an engineered microbial host and efficiently ligate the intracellularly produced monomers.

**Figure 1:**
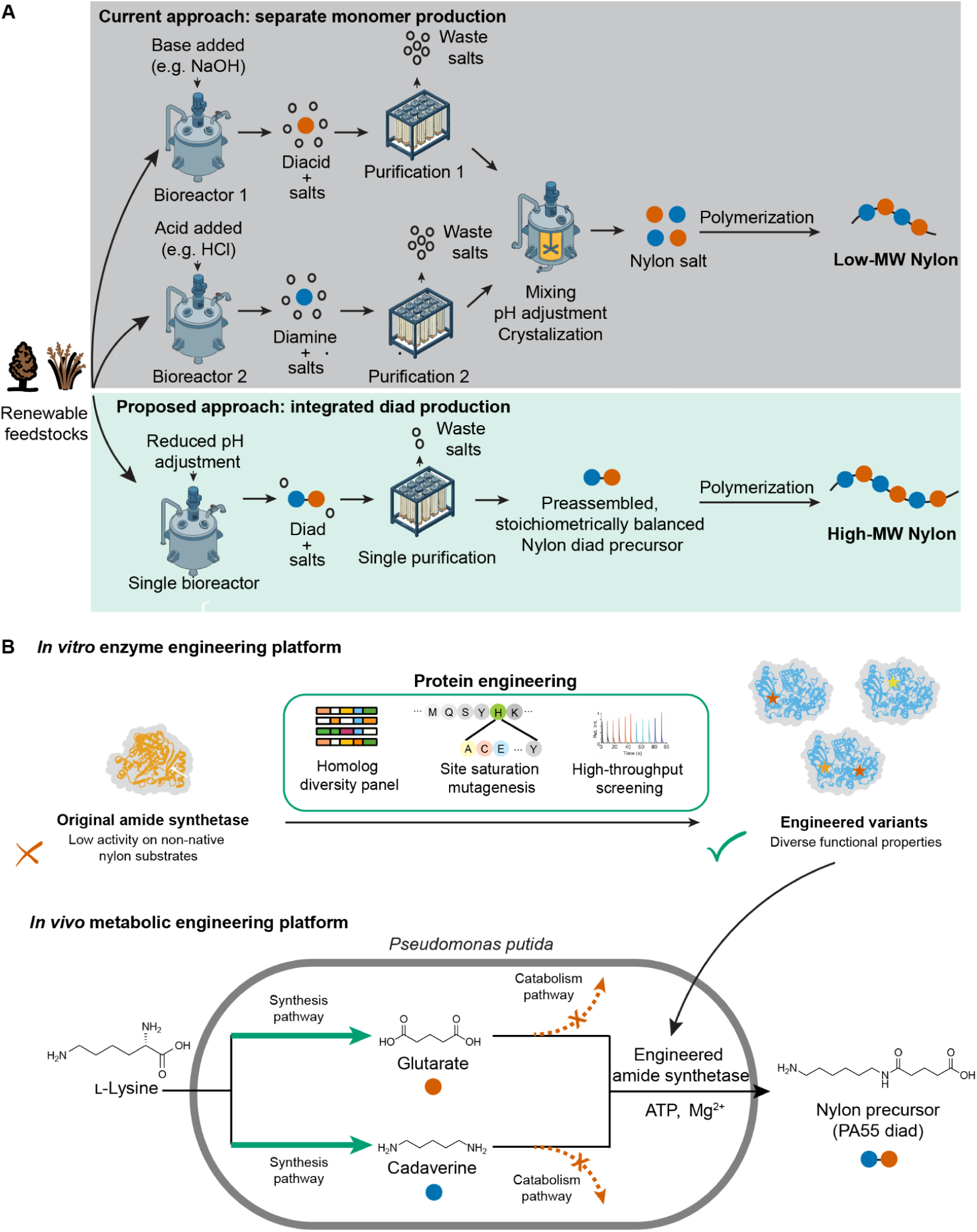
Overview of the microbial synthesis of bio-advantaged oligomeric nylon precursors. A) Comparison of conventional route based on separate microbial production and purification of dicarboxylic acid and diamine monomers with a proposed integrated route in which monomer biosynthesis and intracellular amide-bond formation occur in a single engineered microorganism. The proposed route could reduce separate unit operations, neutralization requirements, and downstream processing before polymerization to nylon. B) Microbial synthesis of nylon diad demonstrated in this study. Homolog screening and site-saturation mutagenesis were used to engineer amide synthetases with improved activity and distinct substrate preferences. In parallel, *Pseudomonas putida* was engineered to produce cadaverine and glutarate through manipulation of their biosynthetic and catabolic pathways. Introduction of an engineered amide synthetase into the engineered host enabled intracellular production of the PA55 diad.

Amide synthetases represent a promising class of biocatalysts for the flexible and selective formation of amide bonds. Previous studies have shown that several amide synthetases can accept non-native dicarboxylic acids and diamines to produce nylon-relevant diads and higher oligoamides, with distinct substrate preferences and product selectivities^15,17^. However, their catalytic activities toward the industrially relevant monomers are often insufficient for efficient biocatalysis, which may limit their role for synthesizing amide oligomers *in vivo*^18^. Enzyme engineering provides an important strategy for improving catalytic activity, altering substrate specificity, and enhancing expression in microbial hosts^19,20^. Mining natural sequence diversity can identify homologs with favorable intrinsic properties, while directed evolution can reveal residues that govern activity and selectivity, enabling the generation of variants with tailored functions. Recent efforts have substantially enhanced amide synthetase activity towards pharmaceutical compound synthesis *in vitro*^21^, but high-throughput engineering and screening of amide synthetases for improved activity on nylon-relevant building blocks has not been explored. Moreover, whether improvements identified *in vitro* could be translated into intracellular conditions remains unclear.

To enable intracellular amide diad biosynthesis, an efficient amide synthetase must be integrated into a microbial host that produces the required precursors. *Pseudomonas putida* is well suited for this purpose because it exhibits broad metabolic versatility, has well-established genetic engineering tools, and can utilize a wide range of renewable carbon sources, including lignin-derived aromatics^22–24^. These features have established *P. putida* as an attractive microbe for nylon monomer production and offer future opportunities to couple nylon precursor synthesis with lignin valorization. Importantly, *P. putida* natively possesses the metabolic pathways required to convert L-lysine into glutarate and cadaverine^25^, the two monomers of the PA55 diad. However, both compounds can be further catabolized through native pathways to be used for growth^26,27^. Although past studies have developed *P. putida* strains that lack these catabolic pathways, efficient co-production of these monomers has not yet been achieved. Moreover, since L-lysine serves as the shared precursor for both cadaverine and glutarate, flux imbalances between the two pathways poses an additional challenge to achieving balanced monomer stoichiometry needed for efficient diad production. Overcoming these limitations therefore requires coordinated metabolic engineering to increase monomer availability while minimizing competing consumption pathways. Such an engineered host could provide a suitable platform for integrating engineered amide synthetases with intracellular monomer biosynthesis to enable PA55 diad production.

In this study, we combined amide synthetase discovery and enzyme engineering with metabolic engineering of *P. putida* KT2440 to enable *in vivo* synthesis of a nylon-relevant diad directly from intracellularly produced monomers (Figure 1B). Through homolog mining and targeted site-saturation mutagenesis, we identified highly active amide synthetases for producing the PA66 diad from adipate and hexamethylenediamine and generated variants with further improvements in activity and substrate selectivity. We also identified key residues that modulate selectivity between PA66 and PA55 diad formation, while structural models generated using Boltz-2 suggested molecular explanations for the effects of these mutations on substrate recognition. In parallel, we engineered *P. putida* to simultaneously produce glutarate and cadaverine from lysine. Heterologous expression of an engineered amide synthetase enabled intracellular ligation of the two monomers and proof-of-concept production of the PA55 diad. Together, this work establishes an integrated platform for *in vivo* oligoamide synthesis by combining metabolic pathway engineering with amide synthetase engineering to facilitate the biological conversion of renewable feedstocks into bio-advantaged precursors for performance-advantaged polyamides.

## Results and discussion

### Construction and screening of an amide synthetase diversity panel

We selected the PA66 diad as the initial target for amide synthetase engineering because of the industrial importance of PA66. Among the previously identified amide synthetases, SfaB was the most active enzyme for ligating adipic acid and hexamethylenediamine to form the PA66 diad.^15^ However, the diad yield was less than 5% even after reaction optimization. To identify homologous enzymes with improved activity that could serve as better starting points for enzyme engineering, we constructed and characterized a diversity panel of 48 SfaB homologs. The amino acid sequence of SfaB (UniProt ID: A0A2H4T912) was used as the query for three independent sequence searches using ProtBLAST/PSI-BLAST and HMMER against the nr70_10_Aug and AlphaFold UniProt50 databases^28^. These searches yielded 20,531 unique sequences, including 271 sequences identified by all three methods. To examine how variation in putative substrate-binding residues might influence activity, we identified 51 potential binding-site residues in the AlphaFold2 model of SfaB from the AlphaFold DataBase^29^ using structural visualization and graph-neural-network-based prediction^30^. Among the 271 overlapping sequences, 53 shared the same amino acid type as SfaB at more than 70% of these predicted binding-site positions, corresponding to at least 36 of the 51 sites. HHfilter^31^ was then applied to this alignment using a minimum coverage threshold of 50% relative to SfaB and maximum pairwise sequence identity thresholds ranging from 30% to 95%, from which 12 maximally diverse homologs were selected. The same selection strategy was applied to the remaining 218 sequences, which showed greater variation at the predicted binding sites, yielding an additional 36 homologs. Three of the 48 selected homologs originated from BSL-2 or BSL-3 organisms and were therefore replaced with three homologs from the broader 20,531-sequence pool that shared less than 30% sequence identity with SfaB. The final homolog panel containing 48 enzymes exhibited pairwise sequence identities ranging from 25% to 50% (Table S1).

To facilitate rapid screening of the SfaB homolog panel without individual protein purification, the 48 selected homologs and SfaB were expressed with N-terminal His tags in *Escherichia coli* BL21(DE3) for lysate-based screening using immediate drop on demand/open port sampling interface mass spectrometry (I.DOT/OPSI-MS).^32^ Formation of the PA66 diad by SfaB, used as the positive control, was initially below the detection limit of the assay; however, doubling the ATP and MgCl₂ concentrations enabled detectable product formation. The homolog panel was therefore screened in cell lysates under these modified conditions, with BL21(DE3) lysate included as a negative control. After overnight reactions, six homologs produced significantly higher levels of diad than SfaB. Among them, AS9 showed the highest improvement, with more than a 180-fold increase in diad production. AS17 and AS23 each increased production by ∼40-fold, AS41 by ∼4-fold, and AS3 and AS8 by ∼3-fold (Figure 2A). The remaining homologs did not significantly improve PA66 diad production, possibly due to limited soluble expression or low intrinsic catalytic activity. Based on these lysate-screening results, AS3, AS8, AS9, AS17, AS23, and AS41 were selected for purification and further *in vitro* validation. Purification of AS3 and AS23 was unsuccessful, while purified AS8, AS9, AS17, and AS41 were tested for PA66 diad production (Figure S1). Consistent with the lysate-screening results, AS9 exhibited the highest activity, with an approximately 12-fold increase relative to SfaB. AS17 showed an approximately 6-fold improvement, while AS8 and AS41 showed approximately 4–5-fold higher activity than SfaB (Figure 2B). Based on these results, AS9 was identified as the most active homolog among the enzyme diversity panel and was selected as the target for subsequent enzyme engineering.

**Figure 2:**
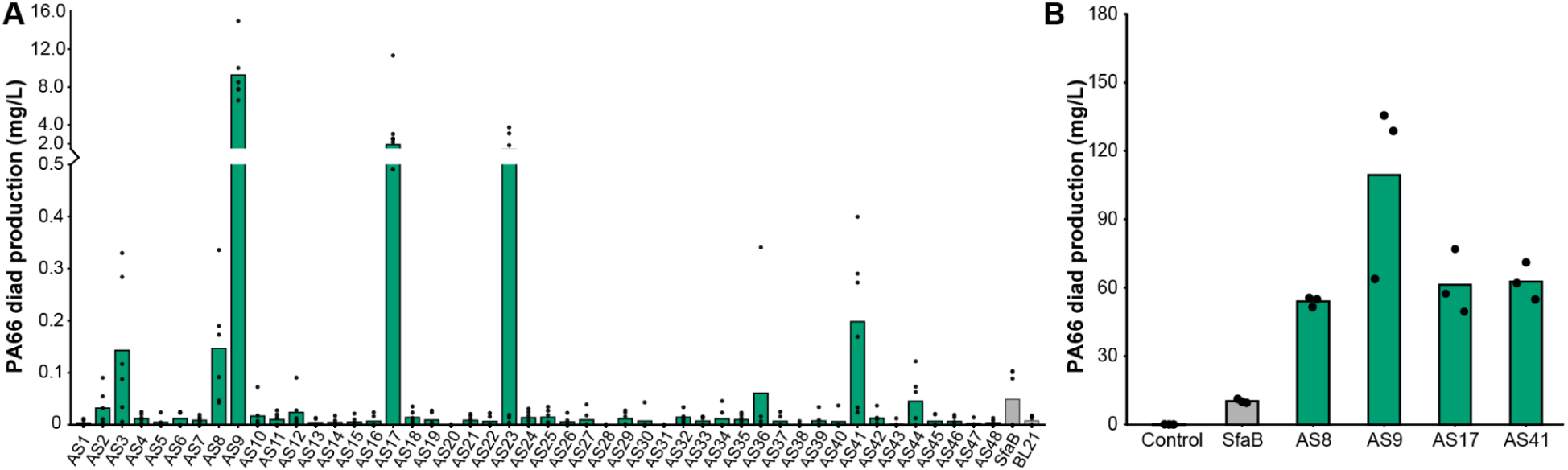
Production of PA66 diad by SfaB diversity panel. **A)** SfaB and 48 SfaB homologs were expressed in *E. coli* and tested in lysate for PA66 diad production. Lysate from BL21(DE3) was included as the negative control. The reaction was carried out in 50 μL containing 100 mM HEPES (pH 8.0), 20 mM ATP, 20 mM MgCl_2_, 5 mM adipate, 5 mM hexamethylenediamine, and 25 μL lysate and were incubated at 30 °C for 16 h with shaking at 200 rpm. Sample size is *N*=6. **B)** SfaB, AS8, AS9, AS17, and AS41 were purified for *in vitro* assays of PA66 diad production. Reactions were carried out in 50 μL containing 100 mM HEPES (pH 8.0), 10 mM ATP, 10 mM MgCl_2_, 5 mM adipate, 5 mM hexamethylenediamine, and 10 μM enzyme and were incubated at 30 °C for 16 h with shaking at 200 rpm. Sample size is *N*=3. All products were assayed using I.DOT/OPSI-MS.

### Enzyme engineering to enhance Nylon diad synthesis

To engineer AS9 for improved PA66 diad synthesis, we first codon optimized the AS9 gene, which increased PA66 diad formation in *E. coli* lysate by approximately 5-fold compared with the original sequence (Table S2 and Figure S2). Next, we selected 48 residues for site-saturation mutagenesis based on three criteria: (i) GNN–predicted binding site residues identified from the AS9 AlphaFold model; (ii) residues corresponding to positions surrounding the substrate-binding pocket lying within within 15 Å of acetyl-AMP in the crystal structure of an acyl-CoA ligase (PDB ID: 8BIQ); and (iii) residues conserved between the two top-performing SfaB homologs, AS9 and AS17. These 48 residues are listed in Figure 3A. Pooled site-saturation mutagenesis libraries were constructed using the codon-optimized AS9 as the parental sequence. To enable rapid screening, lysate assays were performed with doubled substrate concentrations (i.e., 10 mM adipate and 10 mM hexamethylenediamine) and a shortened reaction time of 3 h. Every variant sequencing (evSeq) analysis identified the mutations present in the screened variants and confirmed that 46 of the 48 intended target sites were covered; variants at positions 278 and 279 were not recovered. Mutations at two unintended positions, 293 and 305, were also detected, possibly introduced during PCR amplification in the library construction. Notably, among the ∼800 screened variants, 32 variants across 13 positions showed approximately two-fold or higher improvement in averaged PA66 diad production compared with wild-type AS9 (AS9 WT) (Figure 3A). Ten top-performing variants from distinct positions were purified and further evaluated *in vitro*. These assays confirmed improved activity for all selected variants, with A215Q, S311T, and A332C showing the highest improvements (>5-fold), whereas A219M and C309T increased activity by ∼4-fold, F249K, G391A, and E436S by ∼3-fold, and V213L and V437A by ∼2-fold (Figure 3B).

**Figure 3:**
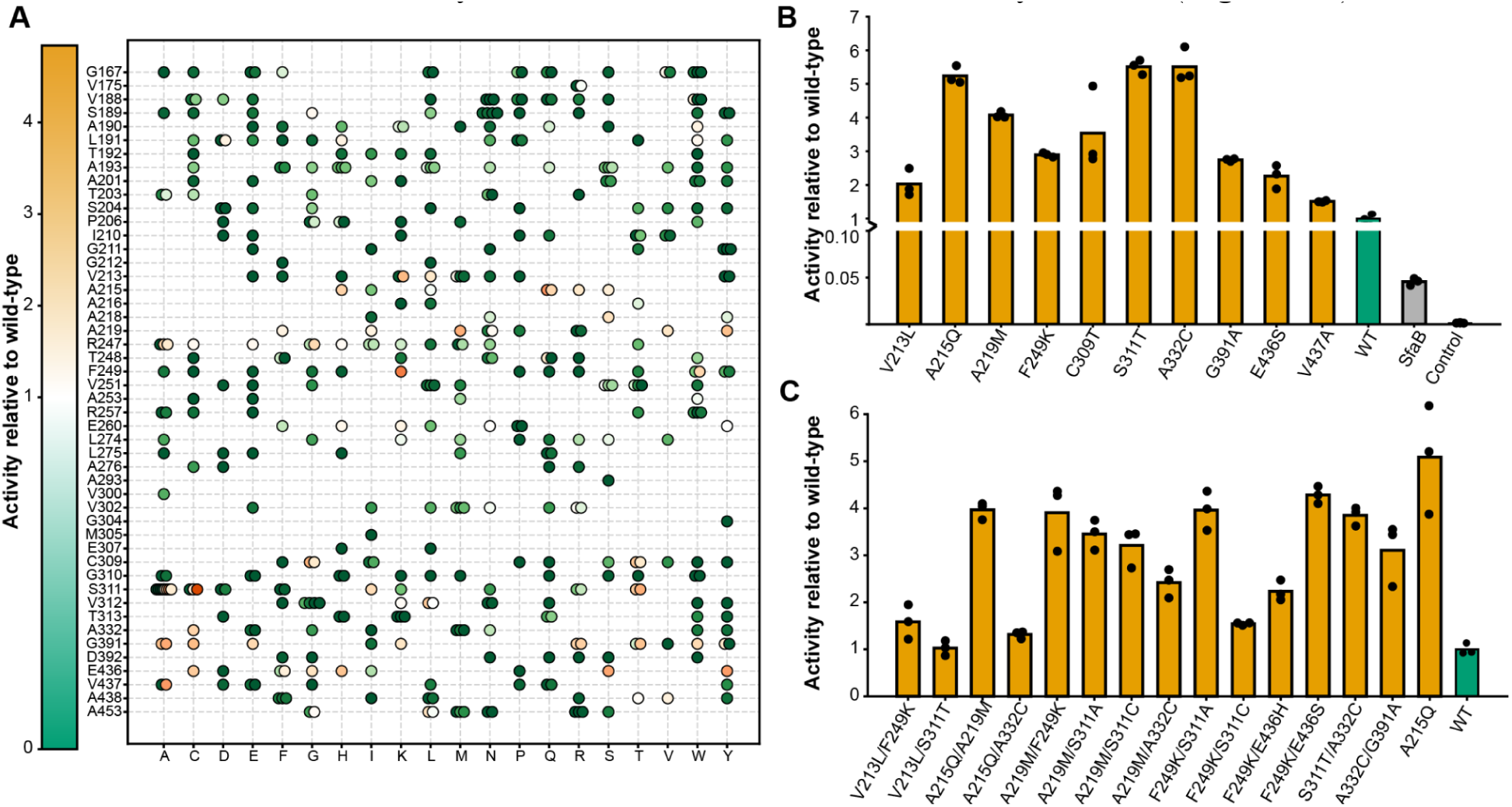
Enzyme engineering of AS9. **A)** Heatmap showing the single site saturation mutagenesis library activity. A pooled single site saturation library of AS9 was expressed and tested in lysate for PA66 diad production. Reactions were carried out in 50 μL containing 100 mM HEPES (pH 8.0), 20 mM ATP, 20 mM MgCl_2_, 10 mM adipate, 10 mM hexamethylenediamine, and 25 μL lysate and were incubated at 30 °C for 3 h with shaking at 200 rpm. **B)** Significantly improved single mutants, AS9 WT, and SfaB were purified for *in vitro* assays of PA66 diad production. Reactions were carried out in 50 μL containing 100 mM HEPES (pH 8.0), 10 mM ATP, 10 mM MgCl_2_, 5 mM adipate, 5 mM hexamethylenediamine, and 10 μM enzyme and was incubated at 30 °C for 4 h with shaking at 200 rpm. **C)** Representative purified double mutants for *in vitro* assays of PA66 diad production. The single mutant A215Q was included as a reference. Reactions were carried out in 50 μL containing 100 mM HEPES (pH 8.0), 10 mM ATP, 10 mM MgCl_2_, 5 mM adipate, 5 mM hexamethylenediamine, and 10 μM enzyme and were incubated at 30 °C for 4 h with shaking at 200 rpm. Products were assayed using I.DOT/OPSI-MS. Sample size is *N*=3.

To test whether beneficial single mutations could be combined to obtain further improvements in PA66 diad synthesis, we constructed a combinatorial double-mutant library using the 32 improved variants identified from the single-mutant screen. The pooled double-mutant library was screened using the optimized lysate assay, with A215Q used as the benchmark because it was the most active single mutant. Among approximately 600 screened variants, no double mutant showed significantly higher activity than A215Q (Figure S3). A small number of double mutants exhibited lysate activities comparable to A215Q and were therefore selected, purified, and evaluated *in vitro* (Figure S1). Consistent with the lysate screen, none of the purified double mutants showed significantly higher activity than A215Q (Figure 3C). Notably, some double mutants showed a substantial decrease in activity after purification compared with their apparent lysate performance. For example, V213L/F249K and F249K/S311C showed activity similar to, or slightly lower than, A215Q in the lysate assay; however, as purified enzymes, their activities were comparable to AS9 WT and more than four-fold lower than A215Q. We hypothesized that the enhanced lysate activities for these double mutants may be associated with increased protein expression, solubility, or stability rather than improved intrinsic catalytic activity. We also manually selected two triple mutants, A215Q/F249K/A332C and A215Q/S311T/A332C, and evaluated them in both lysate and purified enzyme assays (Figures S3-S4). However, neither triple mutant showed higher activity than A215Q. Overall, combining beneficial single mutations did not suggest additive or synergistic improvements, and A215Q remained the most active variant identified.

### Functional and structural characterization of engineered AS9 variants

We next sought to characterize representative improved single mutants by determining their steady-state kinetic parameters. However, the apparent *K*_m_ values were sufficiently high that the Michaelis–Menten curves did not reach saturation under the tested substrate concentrations, preventing the determination of *k*_cat_ and *K*_m_. Full kinetic characterization of SfaB was also not feasible because its activity for PA66 diad formation was very low. Therefore, instead of comparing complete kinetic parameters, we compared apparent reaction rates measured between 10 and 20 min at 100 mM adipic acid for purified SfaB, AS9 WT, and selected AS9 variants A215Q, S311T, and A332C (Table 1). Under these conditions, AS9 showed more than 600-fold higher activity than SfaB. The improved variants A215Q, S311T, and A332C also showed higher activity than AS9 WT, with A215Q exhibiting the largest improvement (∼2.3-fold), followed by S311T and A332C (∼1.6-fold). These results confirm that the selected mutations enhance PA66 diad synthesis and suggest that future engineering should focus on improving substrate affinity.

**Table 1.** Apparent reaction rates of variants on PA66 diad synthesis.

| Enzyme | Normalized rate (min<sup>-1</sup>) |
|---|---|
| SfaB | 0.012±0.002 |
| AS9 WT | 6.5±0.9 |
| A215Q | 15±1 |
| S311T | 11±5 |
| A332C | 10.9±0.5 |

To determine whether the elevated lysate signals observed for selected double mutants reflected improved catalytic activity or increased enzyme expression, we performed proteomics analysis to quantify protein abundance (Figure S5). The double mutants V213L/F249K and F249K/S311C, which showed higher product formation in lysate but similar activity to AS9 WT after purification, exhibited substantially higher expression levels, with approximately 1.7-fold and 2.0-fold increases, respectively. These results suggest that their enhanced lysate activity was largely attributable to increased enzyme abundance rather than improved intrinsic catalytic activity. Interestingly, A215Q, the most active single mutant, also showed increased expression, with an approximately 2.5-fold higher abundance than AS9 WT. In contrast, the corresponding single mutants included in the double-mutant combinations, V213L, F249K, and S311C, showed expression levels comparable to AS9 WT.

To extend the application of the engineered amide synthetases beyond PA66 diad synthesis, we next evaluated their activity for synthesis of the PA55 diad, formed from glutarate and cadaverine. The PA55 diad was selected because both monomers can be produced intracellularly from L-lysine, making this diad particularly suitable for *in vivo* production. We therefore investigated the activity of SfaB, AS9, and the AS9 mutants for production of the PA55 diad. AS9 and the engineered variants were first screened in *E. coli* lysates using glutarate and cadaverine as substrates. After 24 hours, F249K gave the largest increase among the single mutants, increasing PA55 diad production by more than 10-fold (Figure S6). Interestingly, this effect was retained in almost all tested F249K-containing variants. To compare the engineered variants directly with SfaB, purified enzymes including SfaB, AS9 WT, V213L, F249K, and V213L/F249K were evaluated under the same conditions (Figure S7). AS9 WT produced more PA55 diad than SfaB, while the engineered variants showed distinct effects on PA55 production. Consistent with the lysate assay, V213L decreased PA55 diad production and showed the lowest activity among the tested enzymes, whereas F249K substantially increased production. The V213L/F249K double mutant also showed higher PA55 diad production than AS9 WT but did not outperform the F249K single mutant. Together, these results identify F249K as a key mutation for enhancing PA55 diad synthesis.

Next, we used computational structural modeling to investigate potential mechanisms underlying the respective enhancements in PA66 diad formation by A215Q and PA55 diad formation by F249K (Figure 4A and 4C). Boltz-2 models^33^ were generated using the protein sequences of AS9 or the AS9 variants. To examine how the modeled catalytic states compared with experimentally characterized adenylating-enzyme structures, WT AS9 models representing the pre-adenylation and acyl-adenylate states were superimposed onto the ATP/Mg^2+^-bound MenE structure (PDB ID: 5BUR) and the *o*-Succinylbenzoyl-CoA-AMP-bound MenE structure (PDB ID: 5GTD), respectively.^34,35^ The overall protein structures showed similar arrangements, and ATP, Mg^2+^, and the acyl-adenylate intermediates occupied comparable positions, supporting plausible configurations for both modeled states (Figures S8 and S9). We therefore examined the models for mutation-specific interactions with the diacid substrates. In the pre-adenylation state, Gln215 in the A215Q variant was positioned near the terminal carboxylate of adipate, suggesting a potential hydrogen bond interaction not present in the WT model that may stabilize substrate positioning and contribute to enhanced PA66 diad formation (Figure 4B). Similarly, Lys249 in the F249K variant was positioned near the terminal carboxylate of glutarate, consistent with a potential salt bridge absent from the WT model that may contribute to enhanced PA55 diad formation (Figure 4D). These contacts were reproducible across ensembles of 100 Boltz-2 models (Figure S10) and were retained in models of the corresponding acyl-adenylate intermediates, suggesting that Gln215 and Lys249 may influence substrate positioning in both the pre-adenylation and post-adenylation states (Figures S11 and S12). However, no notable mutation-specific differences were observed in the modeled amine-attack states. Experimental structure determination of the enzyme–substrate and enzyme-intermediate complexes would more definitively establish the molecular basis of substrate recognition and product selectivity.

**Figure 4.**
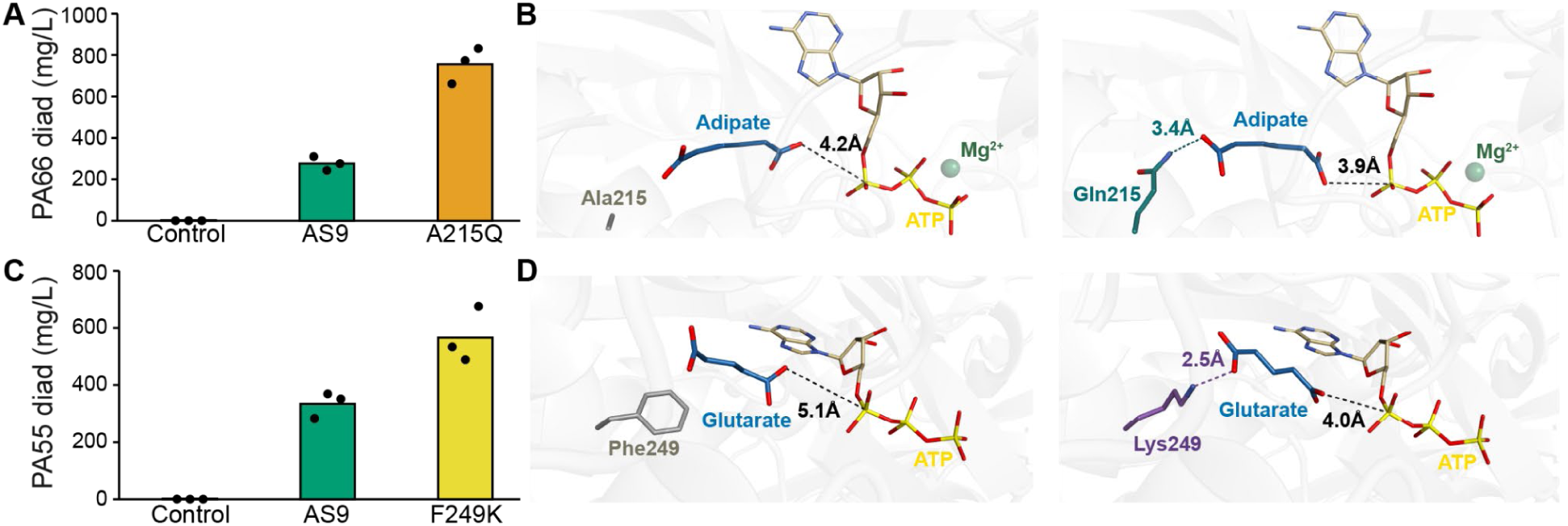
Computational structural analysis of selected AS9 variants with enhanced PA66 and PA55 diad formation. **A)** Comparison of PA66 diad formation by AS9 WT and A215Q in *in vitro* assays. The reactions were performed in 50 μL containing 100 mM HEPES (pH 8.0), 10 mM ATP, 10 mM MgCl_2_, 10 mM adipate,10 mM hexamethylenediamine, and 10 μM enzyme and were incubated at 30 °C for 24 h with shaking at 200 rpm. Products were assayed using I.DOT/OPSI-MS. Sample size is *N*=3. **B)** Representative poses from Boltz-2 cofolded models of AS9 WT and A215Q with adipate. Gln215 (cyan sticks) is positioned near the terminal carboxylate of adipate with a potential hydrogen-bonding interaction (shown as a green dashed line) that is absent for Ala215 in WT (gray sticks). **C)** Comparison of PA55 diad formation by AS9 WT and F249K in *in vitro* assays. Reactions were performed as described in **A**, except that glutaric acid and cadaverine were used as substrates. **D)** Representative pose from Boltz-2 cofolded models of AS9 WT and F249K with glutarate. Lys249 is positioned near the terminal carboxylate of glutarate with a potential salt-bridge interaction (shown as a purple dashed line) that is absent for Phe249 in WT (gray sticks). Black dashed lines indicate the distances between the substrate carboxylate group and α-phosphate phosphorus of ATP.

### Metabolic engineering for biosynthesis of Nylon intermediates

After generating engineered AS9 enzymes with improved activity for producing the PA55 diad, we next sought to engineer a bacterium to fully biosynthesize the diad *in vivo* from renewable feedstocks. *P. putida* KT2440 was selected as the microbial host for this system, as it can natively produce the monomers of the PA55 diad, cadaverine and glutarate, from the amino acid L-lysine. However, *P. putida* is also capable of catabolizing these monomers for growth (Figure S13). Cadaverine catabolism is mediated by two transaminases, PP_5182 and PP_2180^27^. Meanwhile, the CsiD and LhgO enzymes in *P. putida’s* glutarate hydroxylation pathway^26^ and the GcdR, GcdH, and GcoT enzymes in its glutaryl-CoA dehydrogenation pathway^36^ are the enzymes responsible for glutarate catabolism (Figure 5A). Deleting these seven genes yielded strain JMP72, which failed to grow on minimal media agar plates with cadaverine or glutarate as the sole carbon source (Figure S14) and did not catabolize either monomer in liquid culture after 72 hours (Figure S15).

**Figure 5:**
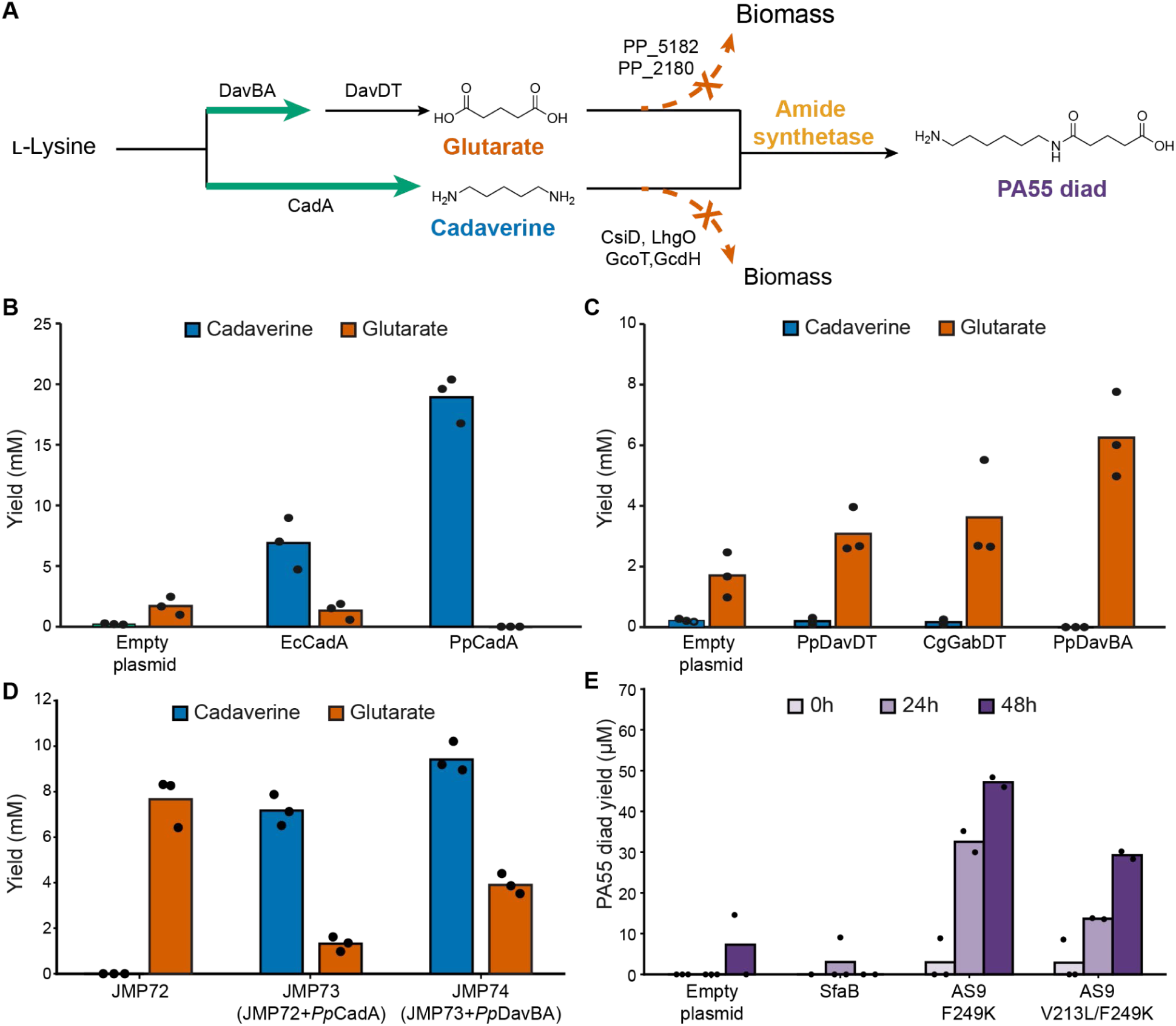
*Pseudomonas putida* strain engineering for monad production. **A)** Graphical overview of cadaverine and glutarate biosynthesis from L-lysine, as well as the genomic modifications made to increase intracellular monomer production. CadA, lysine decarboxylase; DavB, lysine 2-monooxygenase; DavA, 5-aminopentanamidase; DavD, Succinate-semialdehyde dehydrogenase; DavT, 4-aminobutyrate aminotransferase; CsiD, carbon starvation induced protein, Fe^2+^/2-KG-dependent glutarate hydroxylase; LhgO, L-2-hydroxyglutarate oxidase; GcoT, putative CoA-transferase family III; GcdH, glutaryl-CoA dehydrogenase. **B)** Titers of cadaverine and glutarate after 48 h from *P. putida* JMP72 cells overexpressing lysine decarboxylases on the pBBR1 plasmid. **C)** Titers of cadaverine and glutarate after 48 h from *P. putida* JMP72 cells overexpressing different enzymes from the AMV pathway on the pBBR1 plasmid. **D)** Comparison of the ability of JMP72-JMP74 cells to produce cadaverine and glutarate when fed with glucose and lysine. **E)** Titers of PA55 diad at 0 h, 24 h, and 48 h from *P. putida* JMP74 cells expressing various amide synthetases. All reactions in B-E were carried out at 30 °C with shaking at 250 rpm. At the beginning of each reaction, cells were supplemented with 34.2 mM (5 g/L) L-lysine and 27.75 mM (5 g/L) glucose. Cells were grown in M9-NG media, with antibiotics if appropriate. All data are presented as the mean of at least two biological replicates, with black dots showing the individual data points used to calculate the mean.

To test whether the PA55 diad could be catabolized, we first incubated cells and cell lysates of *P. putida* AG5577, which natively catabolizes cadaverine and glutarate, with 2.3 mM (0.5 g/L) PA55 diad in minimal media for 48 hours and did not detect cell growth (Figure S16) or a decrease in PA55 diad concentration (Figure S17). To assess whether *P. putida* could evolve to metabolize the diad, we also performed an adaptive laboratory evolution experiment using AG5577. After ∼98 generations of growth with 0.8 g/L PA55 diad and 0.1 g/L each of cadaverine and glutarate in M9 media, we observed no substantial increase in growth that would suggest the evolution of a latent diad hydrolase (Figure S18).

JMP72 was then further engineered to simultaneously biosynthesize cadaverine and glutarate from lysine. *P. putida* converts lysine to cadaverine in a single decarboxylation step catalyzed by its native lysine decarboxylase, *Pp*CadA^25^. As an alternative, we also tested an engineered alkaline resistant variant of the *E. coli* lysine decarboxylase, *Ec*CadA-M2, which has been reported to support high-titer cadaverine production in *E. coli*^37^. To determine which enzyme performs better in our strain, we expressed both *Pp*CadA and *Ec*CadA-M2 on the pBBR1 plasmid in JMP72. Upon exogenous supplementation with 34.2 mM (5 g/L) L-lysine and 27.75 mM (5 g/L) glucose, cells containing pBBR1_*Pp*CadA produced 18.9 mM cadaverine after 48 hours, compared to only 6.9 mM from cells containing pBBR1_*Ec*CadA-M2 (Figure 5B). Interestingly, cells expressing *Pp*CadA and *Ec*CadA-M2 also produced 8.9 mM and 19.2 mM glutarate, respectively, which suggests that lysine flux is strongly directed toward glutarate production even without additional metabolic engineering for glutarate production.

Meanwhile, *P. putida* can convert lysine to glutarate through the AMV pathway, which is composed of four enzymatic steps catalyzed by DavBADT. DavB and DavA convert lysine to 5-aminovaleric acid, with their encoding genes located adjacent to one another on the *P. putida* genome^25^; DavD and DavT then catalyze the subsequent conversion of 5-aminovaleric acid to glutarate, with *davD* and *davT* similarly located next to each other. We hypothesized that overexpressing either *davBA* or *davDT* would increase endogenous glutarate production. Notably, Han et al. (2020)^36^ compared the activity of these genes to their homologs in *Corynebacterium glutamicum* and found that *C. glutamicum cells* co-expressing *Pp*DavBA and *Cg*GabDT produced the highest glutarate titer among all combinations tested^38^. Building on this, we also expressed *Cg*GabDT, the *C. glutamicum* homolog of DavDT, in *P. putida* and compared its activity to native DavBA and DavDT. After 24 hours of incubation with 34.2 mM (5 g/L) lysine and 27.75 mM (5 g/L) glucose, JMP72 cells expressing *Pp*DavBA produced 6.2 mM glutarate, while cells expressing *Pp*DavDT and *Cg*GabDT produced 3.0 mM and 3.6 mM, respectively (Figure 5C). Notably, no cadaverine was detected in any of these glutarate-overexpressing strains, in contrast to the glutarate levels observed when overexpressing the lysine decarboxylases for cadaverine production.

Although plasmid-based expression allows for rapid screening and comparison of enzyme activities, the need for antibiotics to prevent plasmid loss poses a challenge for future work and industrial-scale application. To address this challenge, we integrated an extra copy of the tested biosynthetic genes into the genome of JMP72. In our plasmid-based experiments, overexpressing *Pp*CadA was most effective for cadaverine production but also generated significant amounts of glutarate, whereas *Pp*DavBA was most effective for glutarate production but yielded no detectable cadaverine. Based on these results, we engineered two derivative strains: JMP73, carrying an additional genomic copy of Pp*cadA*, and JMP74, carrying additional genomic copies of both Pp*cadA* and Pp*davBA*. We then compared the ability of JMP73 and JMP74 to produce cadaverine and glutarate from lysine, using JMP72 as a baseline (Figure 5D). After 48 hours of incubation with 34.2 mM (5 g/L) exogenous lysine and 27.75 mM (5 g/L) glucose, JMP73 generated 7.2 mM cadaverine and 1.3 mM glutarate, while JMP74 produced 9.4 mM cadaverine and 3.9 mM glutarate. Notably, JMP72 accumulated the most glutarate of the three strains (7.7 mM after 48 hours) but produced no detectable cadaverine within that timeframe. Since JMP74 outperformed JMP72 and JMP73 in generating both monads simultaneously, this strain was selected for subsequent testing of *in vivo* PA55 production.

### *In vivo* PA55 diad synthesis

Having established simultaneous production of glutarate and cadaverine in JMP74, we next introduced amide synthetases to assess intracellular PA55 diad formation. SfaB and the engineered AS9 variants F249K and V213L/F249K were heterologously expressed from plasmid pBBR1 in JMP74 and evaluated for diad production from exogenously supplied glucose and lysine (Figure 5E). Expression of the engineered F249K and V213L/F249K variants resulted in formation of the PA55 diad, demonstrating that the intracellularly produced glutarate and cadaverine could be enzymatically ligated within the engineered *P. putida* host. Consistent with the measured *in vitro* activities, diad production was higher using the AS9 F249K mutant. The differences between *in vitro* and *in vivo* yields are likely due to the constraints imposed by the intracellular environment. Previous studies have shown that enzyme performance measured *in vitro* may not fully reflect the activity *in vivo*, where substrate diffusion and availability can become limiting.^39^ Whole-cell biocatalysis can also be constrained by intracellular metabolic competing processes.^19^ Further improvement may require not only continued enzyme engineering of AS9, but also screening strategies to evaluate enzyme performance under *in vivo* conditions.

### Conclusion

In this work, we combined enzyme and metabolic engineering to enable *in vivo* production of a process-advantaged Nylon diad precursor from renewable substrates. Through bioprospecting and enzyme engineering, we identified amide synthetase variants with greater than 40-fold improved activity for synthesis of the PA66 diad and 2.5-fold improved activity for synthesis of the PA55 diad. We then engineered a strain of *P. putida* KT2440 that simultaneously synthesizes both cadaverine and glutarate and, using an engineered amide synthetase, ligates these intermediates *in vivo* into the PA55 diad. Additional metabolic engineering could increase yields of the intermediates and assimilate additional feedstocks such as lignin-derived aromatic compounds. In parallel, *in vivo* enzyme engineering can be used to select for enzyme variants with improved activity under physiological conditions. Achieving high diad yields could provide process advantages compared to traditional biosynthetic methods for Nylon precursors, by potentially decreasing both capital and operating expenses for biosynthesis while also simplifying polymerization.

## Data availability

All enzyme sequence/activity data supporting this work are available in the DOE Biological and Environmental Research (BER) KBase Data Lakehouse under the “ideas” tenant with the namespace “amide_synthetases”. The data is organized into a relational schema developed for this work to conform with current DOE BER guidelines. The lakehouse is accessible at https://hub.berdl.kbase.us to KBase account holders that have been approved for lakehouse access ( to request access). The data is publicly available with unrestricted access for browsing and immediate download at the IDEAS KBase Lakehouse Portal: https://gen2.kbase.us/portals/ideas/.

Proteomics raw data and search results were deposited in both the MassIVE and ProteomeXchange repositories under accessions MSV000103410 and PXD084961, respectively.

## Acknowledgements

Research was primarily sponsored by the Laboratory Directed Research and Development Program of Oak Ridge National Laboratory, managed by UT-Battelle, LLC under Contract No. DE-AC05-00OR22725, for the U. S. Department of Energy. RZ, JF, CH, and AR were supported by the Intelligent Design Assistant for Enzyme Discovery and Biosynthetic Pathway Optimization project, funded by the U.S. Department of Energy, Office of Science, Biological and Environmental Research under Award Number DOE-112-VM-PRJ1013467.

## Conflicts of interest

LQ, JT, and JKM are inventors on a pending patent application based, in part, on results presented in this manuscript.

## Author contributions

Liangyu Qian: Biochemistry, enzyme engineering and structural analysis

Jeremy Tang: Metabolic engineering

Ruijie Zhu: Structural analysis

Nikolas Capra: Structural analysis, identification of mutational targets

Delyana Vasileva: Enzyme library construction and sequencing

Dana L. Carper: Metabolite and proteomic analysis

Jerry M. Parks: Structural modeling and analysis

Jose P. Faria: Data schema development

Vilmos Kertesz: Metabolite analysis

Arvind Ramanathan: Structural analysis

Christopher S. Henry: Data management

Richard J. Giannone: Proteomic experiments and analysis

John F. Cahill: Metabolite analysis

Serena H. Chen: Homolog and mutation selection

Joshua K. Michener: Conceptualization and supervision

## Methods

### Materials and reagents

LB agar, LB medium and Terrific Broth (TB) were purchased from BD Difco. All chemicals were purchased from ThermoFisher, Sigma Aldrich, Alfa Aesar, or Tokyo Chemical Industry (TCI).

### Synthesis and expression of diversity panel enzymes

The DNA sequences of the diversity panel enzymes were synthesized with a N-terminal His_6_ tag for purification and cloned into pET-28a(+) by GenScript (Piscataway, NJ, USA). AS7(GenBank: MTV26798.1) and AS45(GenBank: OJY43968.1) were codon-optimized as required for DNA synthesis by Genscript. Plasmids were transformed into competent *E. coli* BL21(DE3) (New England Biolabs, Ipswich, MA, USA) according to the manufacturer’s protocol. For expression of the diversity panel, transformants were grown overnight at 37 °C with shaking at 250 rpm in 96-well deep-well plates containing 500 µL of LB medium per well supplemented with 50 µg/mL kanamycin. Each overnight preculture was then subcultured by transferring 40 µL into a new 96-well deep-well plate containing 460 µL of TB supplemented with 50 µg/mL kanamycin. Cultures were grown at 37 °C with shaking at 250 rpm until the OD600 reached 0.6–0.8. Protein expression was induced by adding isopropyl β-D-1-thiogalactopyranoside (IPTG) to a final concentration of 0.25 mM, and cultures were incubated overnight at 20 °C with shaking at 250 rpm. Plates were centrifuged at 4 °C and 4000 × g for 1 h. The supernatant was discarded, and cell pellets were frozen at −80 °C for at least 1 h. Thawed cell pellets were resuspended in 250 µL of lysis buffer containing 50 mM HEPES, pH 8.0, 1 mg/mL lysozyme, 1 mM phenylmethylsulfonyl fluoride (PMSF), and 0.01 mg/mL polymyxin B sulfate (PMBS). Cells were lysed by shaking at 37 °C and 200 rpm for 1 h. Cell debris was removed by centrifugation at 4 °C and 4000 × g for 1 h, and the resulting supernatants were used directly for enzymatic assays.

### Enzyme purification

His-tagged SfaB, AS3, AS8, AS9, AS17, AS23, AS41, and AS9 variants were expressed and purified using a protocol adapted from previously reported methods. A colony or glycerol stock of *E. coli* BL21(DE3) containing plasmid DNA was used to inoculate 5 mL of LB medium supplemented with 50 µg/mL kanamycin. The culture was incubated at 37 ℃ and 250 rpm overnight. One mL of overnight culture was then transferred into 100 mL of Terrific Broth supplemented with 50 µg/mL kanamycin and incubated at 37 °C with shaking at 250 rpm until the OD600 reached 0.4–0.6. Protein expressions were induced by the addition of IPTG to a final concentration of 0.1 mM, after which the cultures were incubated overnight at 20 °C with shaking. Cells were collected by centrifugation at 4000 × g for 40 min at 4 °C and resuspended in 5 mL of lysis buffer containing 50 mM HEPES, 300 mM NaCl, 10 mM imidazole, 10 mM MgCl_2_, and 10% glycerol, pH 8.0. Cell suspensions were lysed by sonication on ice, and insoluble material was removed by centrifugation at 10,000 rpm for 30 min at 4 °C. The clarified lysate was passed through a 0.22 µm MCE filter before purification by immobilized metal affinity chromatography using an ÄKTA Start FPLC system (Cytiva, Marlborough, MA, USA) equipped with a 5 mL HisTrap column (Cytiva). Lysates were loaded onto the column at 3 mL/min, followed by washing with buffer containing 50 mM HEPES, 300 mM NaCl, 30 mM imidazole, 10 mM MgCl_2_, and 10% glycerol, pH 8.0. Bound proteins were eluted at 3 mL/min using elution buffer composed of 50 mM HEPES, 300 mM NaCl, 250 mM imidazole, 10 mM MgCl_2_, and 10% glycerol, pH 8.0. Eluted proteins were concentrated using Amicon Ultra centrifugal filters with a 10 kDa molecular weight cutoff and buffer exchanged into storage buffer containing 50 mM HEPES, 100 mM NaCl, 10 mM MgCl_2_, and 10% glycerol, pH 8.0. Protein purity was assessed by SDS-PAGE, and protein concentrations were determined using a NanoDrop 1000 spectrophotometer (Thermo Scientific) with the storage buffer as the blank. Extinction coefficients and theoretical molecular weights were calculated using ProtParam on the ExPASy Proteomics Server, and apparent molecular weights were further evaluated by SDS-PAGE. Purified enzymes were stored at −80 °C until used in activity assays.

### In vitro enzyme activity assays

For lysate screening, enzymatic reactions were carried at 50 μL containing 100 mM HEPES (pH 8.0), 20 mM ATP, 20 mM MgCl_2_, 25 μL lysate, 5 or 10 mM disodium adipic acid and 5 or 10 mM hexamethylenediamine hydrochloride, and was incubated at 30 °C for 16 h or 3h with shaking at 200 rpm. The reaction was quenched by adding 50 μL methanol. The samples were centrifuged at 4,000 rpm for 10 min, and the supernatant was subjected to MS analysis to determine the formation of PA66 diad. For purified enzyme assays, a typical enzymatic reaction was carried at 50 μL containing 100 mM HEPES (pH 8.0), 10 mM ATP, 10 mM MgCl_2_, 10 μM enzyme, 5 mM disodium adipate and 5 mM hexamethylenediamine hydrochloride, and was incubated at 30 °C for 16 h with shaking at 200 rpm. The reaction was quenched by adding 50 μL methanol. The samples were centrifuged at 4,000 rpm for 10 min, and the supernatant was subjected to MS analysis to determine the formation of PA66 diad.

### AS9 mutation library construction

Single site-saturation mutagenesis library was constructed using commercially synthesized gene fragments (Twist Bioscience). The 48 targeted residues were divided into eight pools, with each pool containing gene fragments designed to introduce saturation mutagenesis at six sites. For each pool, the corresponding pooled gene fragments were amplified and assembled with the linearized AS9 expression-vector backbone using Gibson assembly. The assembly reactions were transformed into *E. coli* BL21(DE3), and individual colonies were randomly picked for subsequent lysate screening. For the combinatorial mutation library, mutations at distant sites were combined by overlap-extension PCR, whereas closely spaced mutations that were difficult to assemble by PCR were generated using synthetic plasmid synthesis (GenScript), including V213L/A215Q, V213L/A219M. A215Q/A219M, A215Q/F249K/A332C and A215Q/S311T/A332C.

### evSeq

The AS9 site-saturation library was sequenced as previously described^40^. The strains were grown overnight in LB containing kanamycin for selection in 96-well plates. Sequencing libraries were prepared by PCR amplification of the regions of interest in each AS9 variant and barcodes were then appended to the resulting amplicons to encode the position of each variant within the original 96-well plates. Amplicon libraries were sequenced in-house on an Illumina MiSeq instrument (Illumina, San Diego, CA). Data analysis was performed using the custom scripts described previously^40^.

### Proteomics analysis

Bacterial samples were processed for proteomic analysis using a lysis workflow based on previously reported methods.^41^ In brief, cells were disrupted for 5 minutes at 1750 rpm in a Geno/Grinder 2010 (SPEX) with 0.15 mm zirconium oxide beads and 100 mM Tris-HCl, pH 8.0. The resulting lysates were brought to 4% SDS and 10 mM dithiothreitol, heated at 90°C, and clarified by centrifugation before further handling. Protein abundance was determined at 205 nm with a Nanodrop OneC spectrophotometer after diluting each sample 20-fold in water. Cysteine residues were then alkylated by adding iodoacetamide to 30 mM and incubating the samples for 15 minutes protected from light. For every biological replicate, about 75 µg of crude lysate was used for digestion. Protein cleanup was performed with the protein aggregation capture (PAC) approach.^42^ Briefly, 3 µg of magnetic beads were added directly to each lysate, after which acetonitrile (ACN) was introduced at 2.33 times the sample volume to yield a final ACN concentration of 70%. The mixtures were vortexed briefly, incubated for 10 minutes, gently resuspended, and incubated for another 10 minutes so that proteins would denature and aggregate onto the beads. Samples were collected on a magnetic rack, the supernatant was discarded, and the bead-bound proteins were washed first with 100% ACN and then with 70% ethanol. After washing, beads and captured proteins were resuspended in 100 mM ammonium bicarbonate, pH 8.0, and digested on-bead with sequencing-grade trypsin at a 1:25 (w/w) trypsin-to-protein ratio. Digestion was carried out overnight at 37°C and continued the next day for an additional 3-4 hours. Peptide digests were acidified to 0.5% formic acid, passed through a 10 kDa MWCO spin filter (AcroPrep Advance 96-well 10K omega filter plate, Pall Corporation), and quantified by NanoDrop. Peptides were measured by nanoelectrospray LC-MS/MS on a Vanquish Neo UHPLC coupled to an Orbitrap Astral mass spectrometer (Thermo Scientific). Each run used a 250 ng peptide injection loaded onto a 15 cm PepMap Neo C18 EASY-Spray column (2 µm particles, 75 µm I.D.; Thermo Scientific) held at 50°C. Solvent A consisted of LC-MS-grade water containing 0.1% formic acid, and solvent B consisted of 80% acetonitrile and 20% water containing 0.1% formic acid. Separation was performed with a 30-minute gradient beginning at 1% B at 0 minutes and increasing to 4% B at 1 minute, 5% B at 2 minutes, 23% B at 19 minutes, 35% B at 24.5 minutes, and 50% B at 26 minutes. The column was then washed by increasing to 99% B from 27 to 29 minutes, returned to aqueous starting conditions at 30 minutes, and equilibrated before the next injection. The flow rate began at 400 nL min-1, was reduced to 300 nL min-1 during the analytical gradient, and was raised to 350 nL min-1 for the wash step.

Spectra were collected in positive-ion mode with data-dependent acquisition (DDA). Survey MS scans were recorded in the Orbitrap at 120,000 resolution across 375-1450 m/z, with a normalized automatic gain control (nAGC) target of 500% corresponding to an absolute target of 5 × 10⁶ ions and a maximum injection time of 5 ms. During each acquisition cycle, the 100 most abundant qualifying precursors with charge states from 2 to 4 were selected, isolated with a 0.7 m/z window, and fragmented. Fragmentation used high-energy collisional dissociation (HCD) at 27% normalized collision energy, and product ions were measured in the Astral analyzer from 150-2000 m/z. MS/MS scans used an nAGC target of 500%, equivalent to 5 × 10⁴ ions, with a 3.5 ms maximum injection time. After selection, precursors were dynamically excluded for 5 seconds with a ±5 ppm mass tolerance, and isotopic peaks were not reconsidered for selection. MS/MS data were interpreted by searching spectra against the reference proteome with the CHIMERYS20 algorithm in Proteome Discoverer 3.2.0 (Thermo Scientific).^43^ Peptide-spectrum matches (PSMs) were evaluated and filtered using Percolator,^44^ with the false-discovery rate controlled below 1% at both the PSM and peptide levels.^45^ Peptide quantities were calculated from chromatographic peak area, assigned to their corresponding proteins, and summed to generate protein-level abundance estimates. Protein abundances were log2-transformed, normalized by local regression (LOESS), and median-centered across the full dataset in R with scripts from InfernoRDN software (v1.1.7995).^46^

### Enzyme velocity calculation

Enzymatic reactions were carried out in 50 μL containing 100 mM HEPES (pH 8.0), 10 mM ATP, 12 mM MgCl₂, 100 mM disodium adipic acid, and 10 mM hexamethylenediamine hydrochloride. SfaB was tested at an enzyme concentration of 10 μM, while AS9 and the AS9 variants A215Q, A332C, and S311T were tested at 0.1 μM. Reactions were incubated at 30 °C with shaking at 200 rpm, and samples were collected at 10 and 20 min. The reactions were quenched by adding an equal volume of methanol, followed by centrifugation at 4,000 rpm for 10 min. The supernatant was subjected to MS analysis to quantify PA66 diad formation. Apparent reaction velocities were calculated from the increase in PA66 diad concentration between 10 and 20 min.

### AS9 mutational effect modeling via Boltz-2 cofolding

All cofolding runs were performed with Boltz-2 (v2.2.1) with 200 sampling steps, 3 recycling steps, default diffusion parameters, and no fixed random seed. Multiple sequence alignments (MSAs) were generated using the ColabFoldMMseqs2 server. To assess the mutational effect of A215Q, unrestrained cofolding was performed for WT AS9 and the A215Q variant with one adipate, one ATP, and one Mg^2+^ ion. Similarly, to assess the mutational effect of F249K, unrestrained cofolding was performed for WT AS9 and the F249K variant with one glutarate, one ATP, and one Mg^2+^. For each system, 100 independent cofolded structures were generated to characterize variability in the predicted ligand-binding poses.

### Plasmid construction and assembly

Oligonucleotide primers were synthesized by Integrated DNA Technologies (IDT) and are listed in *Supplementary File 1: Table S3*. Q5 High Fidelity 2x Master Mix from New England Biolabs (NEB) was used for DNA amplification, and gel-suspended linearized DNA was extracted by using the Zymoclean Gel DNA Recovery Kit from Zymo Research. Plasmids were assembled from gel-purified DNA using the 2x Gibson Assembly Master Mix from NEB, where the typical Gibson assembly protocol in a thermocycler was a 20-minute reaction at 50 °C.

### Plasmid cloning and transformation

Once assembled, plasmids were transformed into chemically competent *E. coli* NEB Stable cells (NEB) via heat shock and recovered in LB media. Transformed cells were plated on antibiotic-supplemented LB-agar and incubated overnight. Individual colonies from overnight plates were screened by colony PCR using DreamTaq 2x Master Mix from Thermo Fisher Scientific. Individual colonies were then picked into LB media containing the appropriate antibiotics. Plasmid DNA was isolated using the QIAprep Spin Miniprep Kit from Qiagen and eluted in MilliQ water. Antibiotics were added at the following concentrations: 50 μg/mL kanamycin, 30 μg/mL gentamicin and 50 μg/mL apramycin. A full list of the plasmids used in this study can be found in *Supplementary File 1: Table S4*. All reagents and kits were used in accordance with the manufacturer’s guidelines.

### Strain construction

We used the pK18mobsacB system to delete the *PP_2180*, *csiD* and *ldgO* genes from *P. putida* AG5577, as described previously^47^. Due to issues in assembling the plasmids necessary for deleting the *PP_5182*, *gcdR*, *gcdH*, and *gcoT* genes in *P. putida AG5577* with the pK18mobsacB system, we instead used the pEMG/pEVS104 knockout system described previously^48^, with the modification of only using *E. coli* WM6026 to deliver the editing plasmid to the *P. putida* acceptor strain. To insert an extra copy of PpLdcC and PpDavBA into the *P. putida* genome, we used the SAGE protocol described by Elmore et al., 2023.^49^

### Plasmid and genome sequencing

All constructed plasmids and engineered strains were sent to Plasmidsaurus Inc. for whole plasmid sequencing and whole genome sequencing, respectively, to verify proper assembly.

### Cadaverine, glutarate, and PA55 diad biosynthesis

For biosynthesizing cadaverine, glutarate, and the PA55 diad *in vivo* through a plasmid-based system, 100-200 ng of the appropriate plasmid were transformed into the appropriate *P. putida* strain via electroporation (0.1 cm cuvette, 1.6 kV, 25 μF, 200 Ω), recovered with LB media for 1 h at 30 °C, then grown overnight on LB-agar plates containing the appropriate antibiotic. If a plasmid was not used (i.e. genes were already inserted or deleted from the *P. putida* genome), cells were resuspended in LB media from a freezer stock and plated on LB media to grow overnight. The resulting colonies from overnight growth were inoculated into 3 mL M9 minimal media supplemented with 0.4% glucose (M9-G) in a culture tube, cultivated for 16 h in a shaking incubator at 30 °C and 250 rpm. The culture was then washed three times with M9 minimal media without any glucose (M9-NG) and resuspended in 3 mL M9-NG, supplemented with antibiotics if necessary. A typical 300 μL biosynthesis reaction contained the following components: 150 μL washed *P. putida* cells (final OD600 ≅ 0.2), 5 g/L glucose, and the appropriate substrates for the reaction.

### Metabolite analysis

Cadaverine, glutarate, PA55 diad and PA66 diad were quantified using I.DOT/OPSI-MS as described in Cahill *et al*.^32^ Enzymatic reactions were diluted 1:100 (v/v) in high performance liquid chromatography grade water amended with 500 nM propranolol and 500 nM succinic acid which acted as an internal standards for droplet normalization in positive and negative ion mode, respectively. Using I.DOT S.100 plates, single 20 nL droplets were ejected and captured into 170 µL/min 75/25/0.1 (v/v/v) acetonitrile/water/formic acid. Data were acquired using either Sciex 7500 or 5500 triple quadrupole mass spectrometers (SCIEX, Concord, Ontario, Canada) in multiple reaction monitoring (MRM) mode with a 200°C source temperature, unit resolution, and 20 ms dwell time for each MRM transitition. Propranolol, PA66 diad, PA55 diad, and cadaverine were acquired in positive ion mode with a 5500V spray voltage and the following transitions: propranolol, mass/charge (*m/z*) 260.10→116.10, collision energy (CE)=26; PA66 diad, *m/z* 245.19→100.11, CE=27; PA55 diad, *m/z* 217.50→86.10[JC2], CE=28; cadaverine, *m/z* 103.12→86.10, CE=15. Succinic acid and glutaric acid were acquired in negative ion mode with a -4500V spray voltage and the following transitions: succinic acid, *m/z* -121.0→-77.0, CE=-17; glutaric acid, *m/z* -131.0→87.0, CE=-18. Product signals were normalized to internal standard to correct for droplet-to-droplet variation and averaged over three technical replicates. Each compound was quantified using a 12-point calibration curve (0-50 µg/mL) of each standard, acquired with every experiment. Any high concentration points that plateaued in response were removed from the 1/x^2^ weighted linear regression. A coefficient of determination (R^2^) > 0.98 was obtained for all curves. In-house developed softwares (ORNL I.DOT-MS Coupler v2.50 and PyFindPeaks) were used for system control and peak integration.

## Notes

https://gen2.kbase.us/portals/ideas/

