## Supplemental Information for "Microbial synthesis of process-advantaged oligomeric nylon precursors"

**for**

[*]These authors contributed equally
[†]To whom correspondence should be addressed: michenerjk@ornl.gov

**Table S1.  SfaB diversity panel tested in this study.**

| **Enzyme** | **Protein accession** |
| --- | --- |
| SfaB | ATY72527.1 |
| AS1 | WP_083559276.1 |
| AS2 | KUO75220.1 |
| AS3 | WP_273010037.1 |
| AS4 | HIF91771.1 |
| AS5 | WP_115518119.1 |
| AS6 | WP_154785813.1 |
| AS7 | MTV26798.1 |
| AS8 | MBK04307.1 |
| AS9 | TEX51524.1 |
| AS10 | WP_170193933.1 |
| AS11 | WP_148067200.1 |
| AS12 | NWH09441.1 |
| AS13 | RPJ19552.1 |
| AS14 | PIU56233.1 |
| AS15 | MYH69441.1 |
| AS16 | OYU00873.1 |
| AS17 | OPY85079.1 |
| AS18 | MBR61928.1 |
| AS19 | RJP60019.1 |
| AS20 | OQY02700.1 |
| AS21 | PSR32374.1 |
| AS22 | OPL10746.1 |
| AS23 | PSR30289.1 |
| AS24 | WP_126863034.1 |
| AS25 | WP_131925528.1 |

| | |
| --- | --- |
| AS26 | WP_073048765.1 |
| AS27 | NNC94335.1 |
| AS28 | RYY28474.1 |
| AS29 | KRB52262.1 |
| AS30 | TDI62043.1 |
| AS31 | MAS40730.1 |
| AS32 | RYY27920.1 |
| AS33 | OJY32785.1 |
| AS34 | OGA24032.1 |
| AS35 | WP_187090542.1 |
| AS36 | WP_067679774.1 |
| AS37 | RJP30968.1 |
| AS38 | WP_208793771.1 |
| AS39 | AJE80426.1 |
| AS40 | WP_168588545.1 |
| AS41 | QPQ34446.1 |
| AS42 | WP_085759742.1 |
| AS43 | OGA42805.1 |
| AS44 | MBB4155089.1 |
| AS45 | OJY43968.1 |
| AS46 | A0A4P6ZVI1-F1 |
| AS47 | A0A2D9ZTX9-F1 |
| AS48 | A0A2U1K5K5-F1 |

**Table S2. DNA sequence of codon-optimized AS9.**

```
ATGGCTGATGGAGCAATGGCGCTATTACACGACGGCTTGGCGCGTTGGGCGGCGACCATGCCGG
ATGAGGAAGCAGTCGCGTTTGGTGACCACCGCCTGTCTTGGGCACAATGGCATGAACGTATCCG
TAGATTAACCGGGGCGTTGGTTGCTCGTGGTATTGGTGCAGGCGACCGTGTTGCCGTGATTGAT
AGAAATCACCTGGCGAGCCTGGATATGATTCTAGCTGCGGGTGCGCTGGGTGCGATTACCGTTC
TGCCGAATTGGCGTTTAAAGGACGCAGAATTAACGTACGTTCTGGGGGATTGTAGCCCGCGTCT
AGTCGTGTTGGGTGCCGCGTTCGTGGACCGCGAGGAGCTGATCCGCATGGCAGCGCCAAGCATC
GAACATGTTGTTCACCTGGACGACGATTACGAATCCTGGCTGAGCAGCGGTACCCCCACCAGTC
CGGCTGCTGATGTGCGCCCTGACACCCCGGTTCTGGTCATCTATACGTCTGGTACAACCGGTGC
GGCGAAAGGCGTTGTGTTCAGCCATAGCGCGCTGATCGCTAATGCAGAGGTGAGCGCATTGACT
GCGCATGCAGAGCCGGGTGACCGCGCATTGACGTCCATGCCGCTGTTTCATATTGGCGGCGTTG
GTGCGGCACTGGCGGCGGTGGAATCCGGCTTGCCGCAGACCATTCTGGCGGATCCAACCCCCGA
CGCAATTGTTCAGGCTATCGAGCAGGGCTGCACCCGCACGTTCCTGGTGCCGGCGGTGATCGAT
CGCATGCTGGAGTCTGGCCAACGTGAGCGTCAGGCACTGGCGTCTCTGTCACTGCTGGCCTATG
GTGGCAGCCCTTGTCCGCGTCCGATTTTGGAAGCCGCTTTGGCGGCCATGCCGGACACCGATAT
TGTGCAGGTCTACGGCATGACCGAACTTTGCGGTTCGGTCACCCAGCTGTCCAACACCGCGCAC
CGTGACAGCGATCACCGTGAGCGCCTCGCTGCGGCTGGACAACTCGTAGACCACGTGGACGTTC
GTATCGTCGACCCAACCACCCTGCTGGATGTGAGCCCGGGCGATACCGGCGAGCTGTGGTTTCG
TACTCCGAAACGTATGCAGGGTTATCTGGGCCAACCGGAAGCGACCGCTCAAGTTATCGTGGAC
GGCGGTTGGCTGCGTACTGGTGACATCGGCCGAATGGATGAAGAAGGTTTCATTTTTATCGTGG
ATAGACTTAAGGATATTATCATCACCGGTGGTGAGAACGTTTTTAGCCCGGAAGTTGAATCGGT
TGTGGCCGAGCACCCGAGCGTTGCCGAGGTTGCAGTTATCGGTATGCCGGATCCGACCATGGGT
GAGCGTGTTACTGCAGTGGTTACGGCGGCTCAAGGCAAGACCGTGGATCCGGACGACGTGATTA
CCTTCACCCGCACGCGTTTAGCTGGCTTCAAATGCCCGCGTACGGTCGTGGTCGTTGACGAATT
GCCGCGCAACGCCAGCGGTAAAGTTCTGAAGCACGAACTGCGTACCTCCATCGCGGCGTCTAAC
GTGGGCGCGTCGTAA
```

**Table S3. Primers used in this study**

| Primer Name | Purpose | Sequence (5’ → 3’) |
| --- | --- | --- |
| pBBR1_BBAmp.F | FWD primer for amplifying the pBBR1 plasmid as a vector for downstream Gibson assembly | CATAGCTGTTTCCTGTGTGAAATTG |
| pBBR1_BBAmp.R | RVS primer for amplifying the pBBR1 plasmid as a vector for downstream Gibson assembly | TAAGCGTTAATATTTTGTTAAAATTCGCG |
| pBBR1_sfaB.F | FWD primer for inserting *sfaB* gene into pBBR1 plasmid | CAATTTCACACAGGAAACAGCTATGgcggaatttaacgaaatgaaaacaacgggag |
| pBBR1_sfaB.R | RVS primer for inserting *sfaB* gene into pBBR1 plasmid | CGCGAATTTTAACAAAATATTAACGCTTAattaaccttacgatcgcttccggacc |
| pBBR1_PpcadA.F | FWD primer for inserting *PpcadA* gene into pBBR1 plasmid | CACACAGGAAACAGCTATGtacaaggacctcaagttcccg |
| pBBR1_PpcadA.R | RVS primer for inserting *PpcadA* gene into pBBR1 plasmid | TAACAAAATATTAACGCTTAcgcgcattccgtgatgcaat |
| pBBR1_EccadAM2.F | FWD primer for inserting *EccadA-M2* gene into pBBR1 plasmid | CACACAGGAAACAGCTATGAACGTGATTGCAATATTGAATCAC |
| pBBR1_EccadAM2.R | RVS primer for inserting *EccadA-M2* gene into pBBR1 plasmid | TAACAAAATATTAACGCTTACTTCTTGCTTTCCTCCTTCAATAC |
| pBBR1_PpdavBA.F | FWD primer for inserting *PpdavBA* gene into pBBR1 plasmid | CACACAGGAAACAGCTATGaacaagaagaaccgccaccc |
| pBBR1_PpdavBA.R | RVS primer for inserting *PpdavBA* gene into pBBR1 plasmid | TAACAAAATATTAACGCTTAgcctttacgcaggtgcagctc |
| pBBR1_PpdavDT.F | FWD primer for inserting *PpdavDT* gene into pBBR1 | CACACAGGAAACAGCTATGcagctcaaagacgctcagttg |

| **Primer Name** | **Purpose** | **Sequence (5’ → 3’)** |
| --- | --- | --- |
| | plasmid | |
| pBBR1_PpdavDT.R | RVS primer for inserting *PpdavDT* gene into pBBR1 plasmid | TAACAAAATATTAACGCTTA<br>ggcgatttcagcgaagcact<br>c |
| pBBR1_CggabDT.F | FWD primer for inserting *CggabDT* gene into pBBR1 plasmid | CACACAGGAAACAGCTATGG<br>TGGAAGATCTCTCATACCGC |
| pBBR1_CggabDT.R | RVS primer for inserting *CggabDT* gene into pBBR1 plasmid | TAACAAAATATTAACGCTTA<br>TCACGGCAAAGCGAGGTAAC |
| pK18mobsacB_BBAmp.F | FWD primer for amplifying the pK18mobsacB plasmid as a vector for downstream Gibson assembly | ggatcctctagagtcgacct<br>gcag |
| pK18mobsacB_BBamp.R | RVS primer for amplifying the pK18mobsacB plasmid as a vector for downstream Gibson assembly | aattcgtaatcatgtcatag<br>ctg |
| pK18mobsacB_PP2180.5F | FWD primer for amplifying upstream region of PP_2180 in *P. putida* | cagctatgacatgattacga<br>attGCGAAAACAAATACCAG<br>GAG |
| pK18mobsacB_PP2180.5R | RVS primer for amplifying upstream region of PP_2180 in *P. putida* | CTGAGAACAGCTAACCAGGC<br>CCTCACTCCATCAAGTTGCG<br>CAGCC |
| pK18mobsacB_PP2180.3F | FWD primer for amplifying downstream region of PP_2180 in *P. putida* | GGCTGCGCAACTTGATGGAG<br>TGAGGGCCTGGTTAGCTGTT<br>CTCAG |
| pK18mobsacB_PP2180.3R | RVS primer for amplifying downstream region of PP_2180 in *P. putida* | ctgcaggtcgactctagagg<br>atccCGCGCTCTCGGCCTTT<br>ACCTG |
| pK18mobsacB_csiDlhgO.5F | FWD primer for amplifying upstream region of *PpcsiD* in *P. putida* | cagctatgacatgattacga<br>attGCATCTAATGGAGATCT<br>GATTG |
| pK18mobsacB_csiDlhgO.5R | RVS primer for amplifying upstream region of *PpcsiD* in | AGTGTCCTGGCTAAAAAAGT<br>AGATGG |

| Primer Name | Purpose | Sequence (5’ → 3’) |
| --- | --- | --- |
| | *P. putida* | |
| pK18mobsacB_csiDlhgO.3F | FWD primer for amplifying downstream region of *PplhgO* in *P. putida* | CCATCTACTTTTTTAGCCAG<br>GACACTCAGCCGGGTAACAC<br>CTTCTG |
| pK18mobsacB_csiDlhgO.3R | RVS primer for amplifying downstream region of *PplhgO* in *P. putida* | ctgcaggtcgactctagagg<br>atccCGAGGGTGTCCAGCAC<br>CGTG |
| pEMG_BBAmp.F | FWD primer for amplifying the pEMG-GRIS plasmid as a vector for downstream Gibson assembly | ctagaggatccccgggtacc |
| pEMG_BBAmp.R | RVS primer for amplifying the pEMG-GRIS plasmid as a vector for downstream Gibson assembly | agtcgacctgcaggcatg |
| pEMG_PP5182.5F | FWD primer for amplifying upstream region of PP_5182 in *P. putida* | catgcctgcaggtcgacttc<br>aggatcgaggttcttccagt<br>tcgg |
| pEMG_PP5182.5R | RVS primer for amplifying upstream region of PP_5182 in *P. putida* | atgtaagcgtttgctaggct<br>agcgttgt |
| pEMG_PP5182.3F | FWD primer for amplifying downstream region of PP_5182 in *P. putida* | acgcttacatgtgcttctcc<br>gttattggaccg |
| pEMG_PP5182.3R | RVS primer for amplifying downstream region of PP_5182 in *P. putida* | ggtacccggggatcctctag<br>cgctgttcgcgcccaac |
| pEMG_gcdRgcdHgcoT.5F | FWD primer for amplifying upstream region of *PpgcdH* in *P. putida* | catgcctgcaggtcgactTC<br>AGTTTCTTGATGGTTTCGGG<br>GGTC |
| pEMG_gcdRgcdHgcoT.5R | RVS primer for amplifying upstream region of *PpgcdH* in *P. putida* | CGCTTTTCATGACCCTGTAG<br>TCAATTATTTTAAACACCTA |
| pEMG_gcdRgcdHgcoT.3F | FWD primer for amplifying downstream region of *PpgcoT* | GACTACAGGGTCATGAAAAG<br>CGGGGAGGCCGT |

| Primer Name | Purpose | Sequence (5’ → 3’) |
| --- | --- | --- |
| | in *P. putida* | |
| pEMG_gcdRgcdHgcoT.3R | RVS primer for amplifying downstream region of *PpgcoT* in *P. putida* | ggtacccggggatcctctag<br>TGTGATTTCTCGCATGGTCA<br>CTTG |
| PpKT_PP2180Seq.F | FWD primer for verifying genomic deletion of PP_2180 in *P. putida* | CAAGGCCTGGGCAGCGAGTT<br>C |
| PpKT_PP2180Seq.R | RVS primer for verifying genomic deletion of PP_2180 in *P. putida* | GCCTGCGGGGGCGACTTG |
| PpKT_PP5182Seq.F | FWD primer for verifying genomic deletion of PP_5182 in *P. putida* | CCGGCTGCATCAGGAAGTTC<br>ATG |
| PpKT_PP5182Seq.R | RVS primer for verifying genomic deletion of PP_5182 in *P. putida* | CGTGCTGAAGAAAGTGCTCA<br>AGCTATAC |
| PpKT_csiDlhgOSeq.F | FWD primer for verifying genomic deletion of *PpcsiD-PplhgO* in *P. putida* | CGATGGTCAGTACGCGAGGC<br>ATG |
| PpKT_csiDlhgOSeq.R | RVS primer for verifying genomic deletion of *PpcsiD-PplhgO* in *P. putida* | CACGAAGTCGATGATGGCCT<br>TGG |
| PpKT_gcdRgcdHgcoTSeq.F | FWD primer for verifying genomic deletion of *PpgcdR-PpgcoT* in *P. putida* | GGCACGTCGATGAATTTTGC<br>ACCC |
| PpKT_gcdRgcdHgcoTSeq.R | RVS primer for verifying genomic deletion of *PpgcdR-PpgcoT* in *P. putida* | CCGATTAACGCTTGCACCCT<br>CTGTATTAC |
| attBCargo_BBAmp.F | FWD primer for amplifying the AG8142 & AG8154 plasmids as a vector for downstream Gibson assembly | GCGTTAATATTTTGTTAAAA<br>TTCGgacgaacaataaggcc<br>tcc |
| attBCargo_BBAmp.R | RVS primer for amplifying the AG8142 & AG8154 plasmids as a vector for | GCTTTCCAGTCGGGAAACgg<br>accaaaacgaaaaaaggc |

| **Primer Name** | **Purpose** | **Sequence (5’ → 3’)** |
| --- | --- | --- |
| | downstream Gibson assembly | |
| attBCargo_InsAmp.F | | gccttttttcgttttggtccGTTTCCCGACTGGAAAGC |
| attBCargo_InsAmp.R | | ggaggccttattgttcgtcCGAATTTTAACAAAATATTAACGC |
| AS9_backbone_R_1 | RVS primer for amplifying the backbone of the plasmid expressing AS9 variants | ACCCGCAGCTAGAATCATATCCAGGCTCGCCAGGTGATTTCTAT |
| AS9_F_1 | FWD primer for amplifying AS9 variant fragments | ATCACCTGGCGAGCCTGGATATGATTCTAGCTGCGGGT |
| AS9_R_1 | RVS primer for amplifying AS9 variant fragments | CTGCACAATATCGGTGTCCGGCATGGCCGCCAAAG |
| AS9_F_2 | FWD primer for amplifying AS9 variant fragments | GGCCATGCCGGACACCGATATTGTGCAGGTCTACG |
| AS9_R_2 | RVS primer for amplifying AS9 variant fragments | TAATCACGTCGTCCGGATCCACGGTCTTGCCTTGA |
| AS9_F_3 | FWD primer for amplifying AS9 variant fragments | GACGCAATTGTTCAGGCTATCGAGCAGGGCTGCAC |
| AS9_R_3 | RVS primer for amplifying AS9 variant fragments | GTGCAGCCCTGCTCGATAGCCTGAACAATTGCGTC |
| AS9_backbone_F_1 | FWD primer for amplifying the backbone of the plasmid | GGCAAGACCGTGGATCCGGACGACGTGATTACCTT |

**Table S4. Plasmids used in this study**

| Plasmid Name | Description | Source |
| --- | --- | --- |
| pJM618 | pBBR1 plasmid for overexpressing the *PpcadA* gene | This study |
| pJM619 | pBBR1 plasmid for overexpressing the *EccadA-M2* gene | This study |
| pJM620 | pBBR1 plasmid for overexpressing the *PpdavAB* gene | This study |
| pJM621 | pBBR1 plasmid for overexpressing the *PpdavDT* gene | This study |
| pJM622 | pBBR1 plasmid for overexpressing the *CggabDT* gene | This study |
| pJM623 | pBBR1 plasmid for overexpressing the *sfaB* gene | This study |
| pJM624 | pBBR1 plasmid for overexpressing the *AS9_V213L_F249K* gene | This study |
| pJM625 | pBBR1 plasmid for overexpressing the *AS9_F249K* gene | This study |
| pJM633 | pK18mobsacB plasmid for deleting the PP_2180 gene from the *P. putida* genome | This study |
| pJM634 | pK18mobsacB plasmid for deleting the *PpcsiD* & *PplhgO* genes from the *P. putida* genome | This study |
| pJM637 | pEMG-GRIS plasmid for deleting the PP_5182 gene from the *P. putida* genome | This study |
| pJM638 | pEMG-GRIS plasmid for deleting the *PpgcdR, PpgcdH & PpgcoT* genes from the *P. putida* genome | This study |
| pJM639 | Plasmid for integrating an extra copy of pLac_*PpcadA* into the *P. putida* genome | This study |
| pJM640 | Plasmid for integrating an extra copy of pLac_*PpdavAB* into the *P. putida* genome | This study |
| AG8142 | attB_BxBI cargo plasmid | [1] |
| AG8154 | attB_R4 cargo plasmid | [1] |
| AG5634 | Plasmid carrying BxBI integrase | [1] |

| | | |
|---|---|---|
| AG5641 | Plasmid carrying R4 integrase | [1] |
| AG5633 | Plasmid carrying ΦC31 integrase | [1] |
| pEMG-GRIS | Plasmid for conducting genomic deletions in *P. putida* | Addgene #225134<br>[2] |
| pBBR1 | Plasmid for overexpressing various genes in *P. putida* | [3] |
| pK18mobsacB | Plasmid for conducting genomic deletions in *P. putida* | [4] |

**Table S5. Strains generated in this study**

| Name | Genotype | Reference |
| --- | --- | --- |
| AG5577 | *Pseudomonas putida* KT2440 Δ*PP_4740*::*BxB1_RV_phi370_ attB* Δ*PP_4217/4218* intergenic::*TG1_BL3_A118_att B* Δ*PP_2876*::*R4_phiBT1_MR11_ attB* | [5] |
| JMP65 | AG5577 Δ*PP_2180* | This work |
| JMP66 | AG5577 Δ*csiD-lhgO* | This work |
| JMP67 | AG5577 Δ*PP_5182* | This work |
| JMP68 | AG5577 Δ*PP_2180* Δ*PP_5182* | This work |
| JMP69 | AG5577 Δ*csiD-lhgO* Δ*gcdR-gcoT* | This work |
| JMP70 | AG5577 Δ*PP_2180* Δ*csiD-lhgO* | This work |
| JMP71 | AG5577 Δ*PP_2180* Δ*csiD-lhgO* Δ*PP_5182* | This work |
| JMP72 | AG5577 Δ*PP_2180* Δ*csiD-lhgO* Δ*PP_5182* Δ*gcdR-gcoT* | This work |
| JMP73 | AG5577 Δ*PP_2180* Δ*csiD-lhgO* Δ*PP_5182* Δ*gcdR-gcoT* attB(BxBI)::*cadA* | This work |
| JMP74 | AG5577 Δ*PP_2180* Δ*csiD-lhgO* Δ*PP_5182* Δ*gcdR-gcoT* attB(BxBI)::*cadA* attB(R4)::*davAB* | This work |

**Table S6. *Pseudomonas putida* and *C. glutamicum* genes used in this study**

| Gene Name | Organism | Genbank Accession Number |
| --- | --- | --- |
| cadA | *Pseudomonas putida* KT2440 | AMM02993.1 |
| davA | *Pseudomonas putida* KT2440 | AAN66013.1 |
| davB | *Pseudomonas putida* KT2440 | AAN66014.1 |
| davD | *Pseudomonas putida* KT2440 | AAN65845.1 |
| davT | *Pseudomonas putida* KT2440 | AAN65846.1 |
| gabD | *Corynebacterium glutamicum 534* | AUI00085.1 |
| gabT | *Corynebacterium glutamicum 534* | AUI00084.1 |
| PP_5182 | *Pseudomonas putida* KT2440 | AAN70747.1 |
| PP_2180 | *Pseudomonas putida* KT2440 | AAN67793.1 |
| CsiD | *Pseudomonas putida* KT2440 | AAN68517.1 |
| LhgO | *Pseudomonas putida* KT2440 | AAN68518.1 |
| GcoT | *Pseudomonas putida* KT2440 | AAN65792.1 |
| GcdH | *Pseudomonas putida* KT2440 | AAN65791.1 |

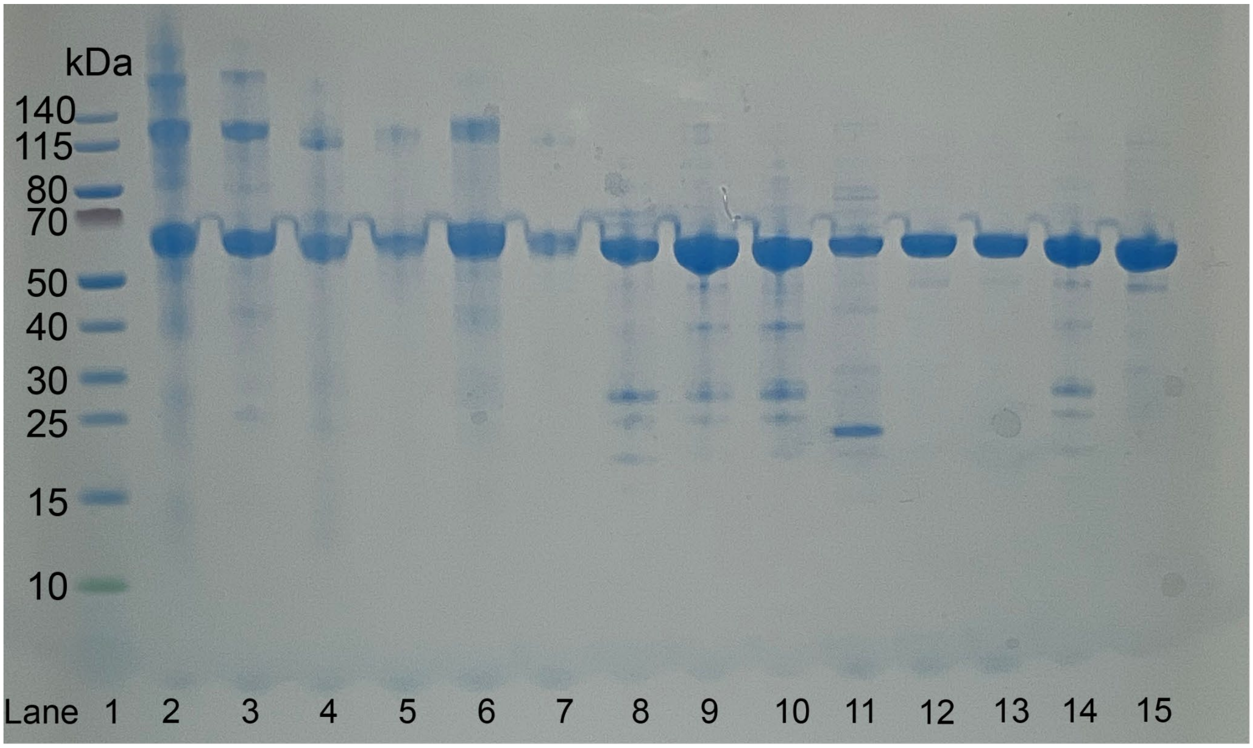


**Figure S1. SDS-PAGE analysis of representative recombinant *N*-terminal His-tagged proteins purified from *E. coli* BL21(DE3)**. NuPAGE gels (4–16%, Invitrogen) were used for protein analysis. Lane 1: protein ladder; lane 2: SfaB (expected size, 65.1 kDa); lane 3: AS8 (57.6 kDa); lane 4: AS9 (57.0 kDa); lane 5: AS17 (62.7 kDa); lane 6: AS41 (60.1 kDa); lane 7: AS9_V213L (57.0 kDa); lane 8: AS9_A215Q (57.0 kDa); lane 9: AS9_S311T (57.0 kDa); lane 10: AS9_A332C (57.0 kDa); lane 11: AS9_G391A (57.0 kDa); lane 12: AS9_F249K (57.0 kDa); lane 13: AS9_V213L/F249K (57.0 kDa); lane 14: AS9_F249K/S311C (57.0 kDa); lane 15: AS9_A215Q/A332C (57.0 kDa); and lane 16: AS9_A215Q/F249K/A332C (57.0 kDa).

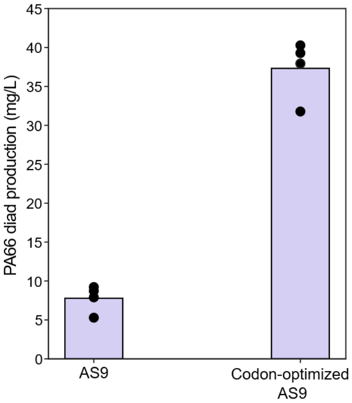


**Figure S2. Comparison of PA66 diad production by original and codon-optimized AS9 in a lysate assay.** Enzymatic reactions were performed in 50 μL containing 100 mM HEPES (pH 8.0), 20 mM ATP, 20 mM $MgCl_2$, 25 μL lysate, 10 mM disodium adipate and 10 mM hexamethylenediamine hydrochloride, and were incubated at 30 °C for 3h with shaking at 200 rpm. The reaction was quenched by adding 50 μL methanol. The samples were centrifuged at 4,000 rpm for 10 min, and the supernatant was subjected to MS analysis to determine the formation of PA66 diad. $N$=4.

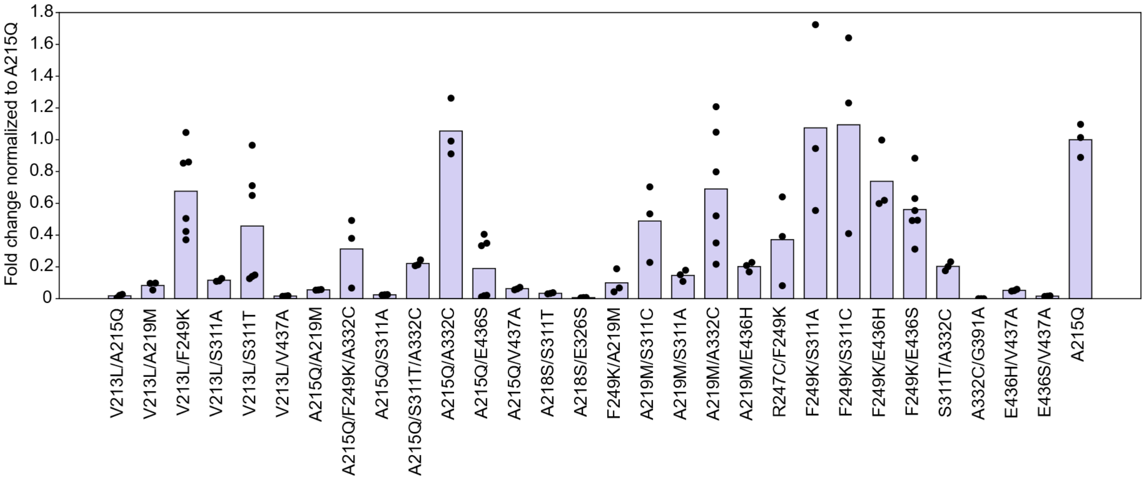


**Figure S3. Lysate-based screening of AS9 double mutants for PA66 diad production.** Enzymatic reactions were performed in 50 μL containing 100 mM HEPES (pH 8.0), 20 mM ATP, 20 mM $MgCl_2$, 25 μL lysate, 10 mM disodium adipate and 10 mM hexamethylenediamine hydrochloride, and were incubated at 30 °C for 3h with shaking at 200 rpm. The reaction was quenched by adding 50 μL methanol. The samples were centrifuged at 4,000 rpm for 10 min, and the supernatant was subjected to MS analysis to determine the formation of PA66 diad. PA66 diad production was normalized to that of A215Q. $N \geq 3$.

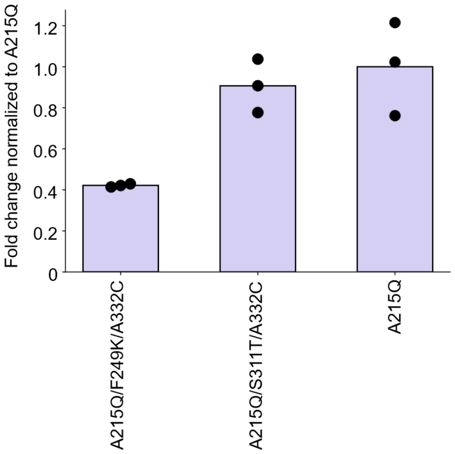


**Figure S4. Purified AS9 triple mutants on PA66 diad production.** Enzymatic reactions were performed in 50 μL containing 100 mM HEPES (pH 8.0), 10 mM ATP, 10 mM $MgCl_2$, 10 μL enzyme, 5 mM disodium adipate and 5 mM hexamethylenediamine hydrochloride, and was incubated at 30 °C for 4h with shaking at 200 rpm. The reaction was quenched by adding 50 μL methanol. The samples were centrifuged at 4,000 rpm for 10 min, and the supernatant was subjected to MS analysis to determine the formation of PA66 diad. PA66 diad production was normalized to that of A215Q. $N$ =3.

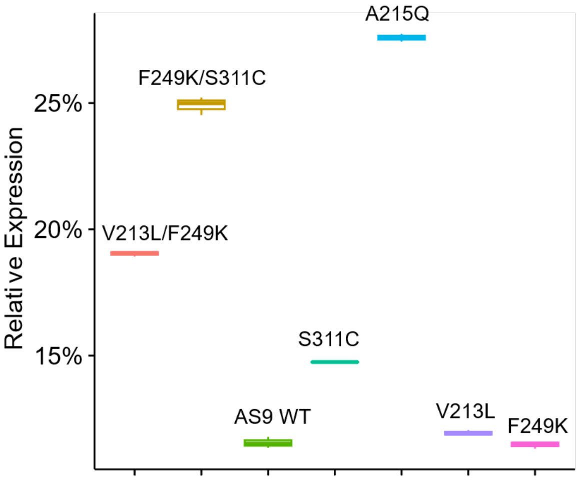


**Figure S5. Proteomics analysis of AS9 WT and selected AS9 variants in *E. coli* lysate.** Proteomics analysis was used to compare the relative expression levels of AS9 WT and selected variants in *E. coli* lysate samples. Horizontal bars indicate relative expression for each variant. $N = 3$.

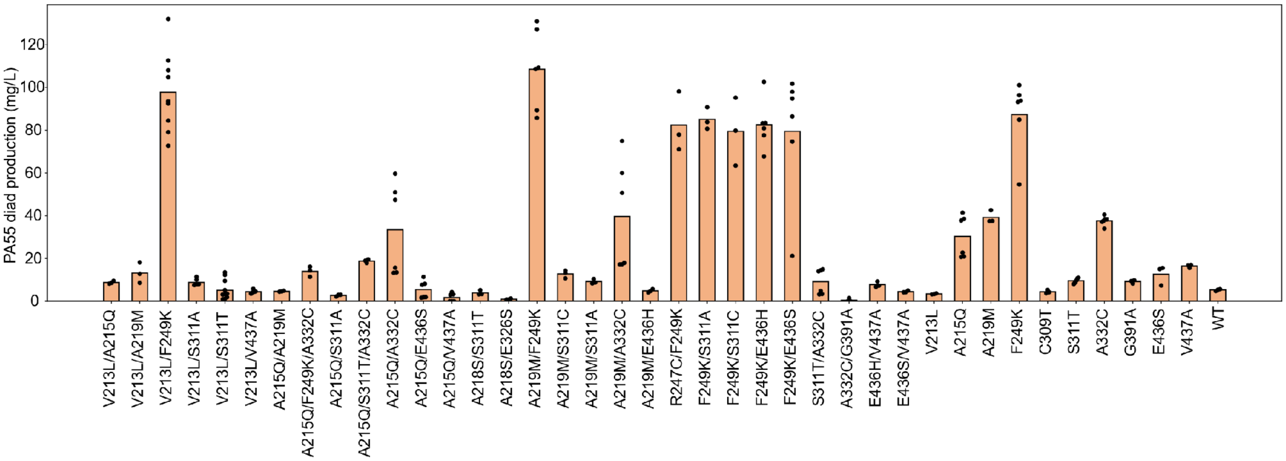


**Figure S6. Lysate-based screening of AS9 WT and engineered mutants for PA55 diad production.** Enzymatic reactions were performed in 50 μL containing 100 mM HEPES (pH 8.0), 20 mM ATP, 20 mM $MgCl_2$, 25 μL lysate, 10 mM disodium glutarate and 10 mM cadaverine dihydrochloride, and were incubated at 30 °C for 24h with shaking at 200 rpm. The reaction was quenched by adding 50 μL methanol. The samples were centrifuged at 4,000 rpm for 10 min, and the supernatant was subjected to MS analysis to determine the formation of PA55 diad. $N \geq 3$.

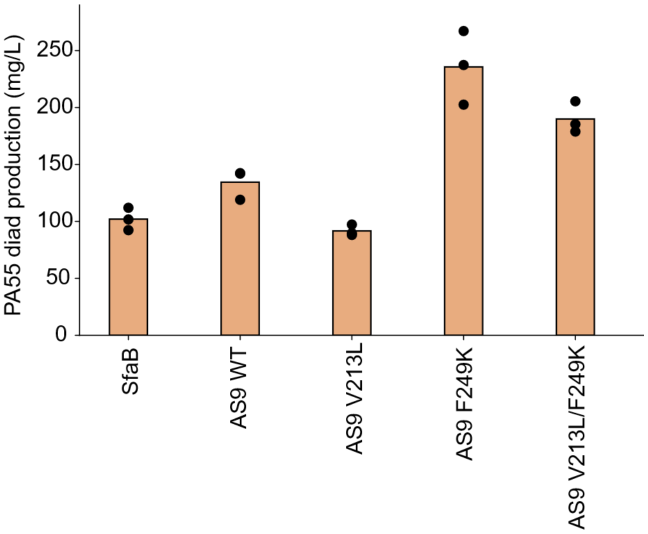


**Figure S7. Selected purified enzyme on PA55 diad production.** Enzymatic reactions were performed in 50 μL containing 100 mM HEPES (pH 8.0), 10 mM ATP, 10 mM $MgCl_2$, 10 μL enzyme, 5 mM disodium glutarate and 5 mM cadaverine dihydrochloride, and were incubated at 30 °C for 24h with shaking at 200 rpm. The reaction was quenched by adding 50 μL methanol. The samples were centrifuged at 4,000 rpm for 10 min, and the supernatant was subjected to MS analysis to determine the formation of PA55 diad. $N$ =3.

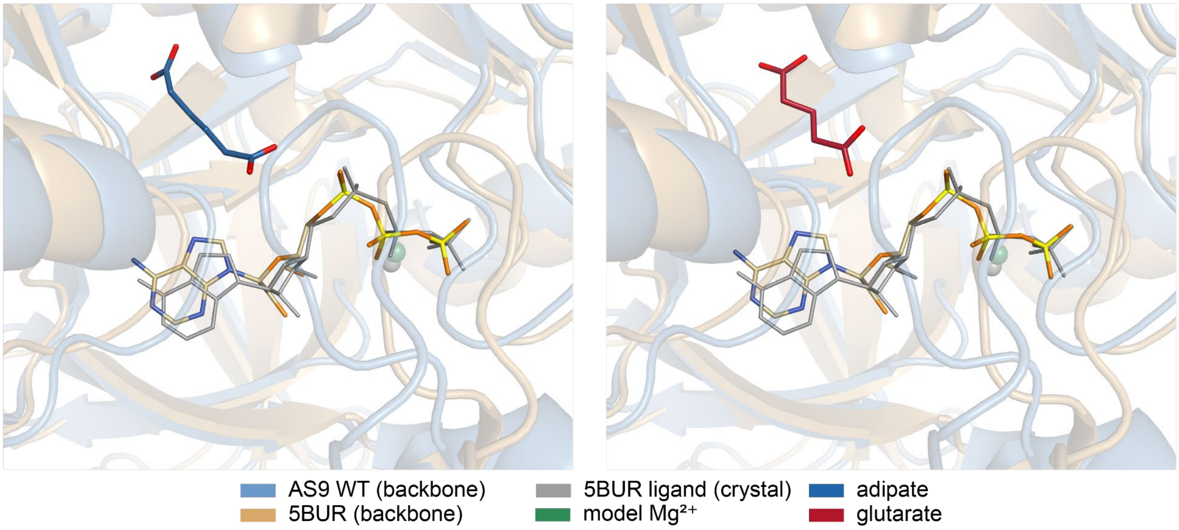


**Figure S8. Structural comparison of modeled pre-adenylation states of AS9 WT with a MenE X-ray structure.** Superposition of the AS9 WT–adipate–ATP–$Mg^{2+}$ model (left) and AS9 WT–glutarate–ATP–$Mg^{2+}$ model (right) onto an X-ray crystal structure of ATP-bound MenE (PDB ID: 5BUR).[6] The superposition was performed using protein Cα atoms only; ligands were not used to determine the fit.

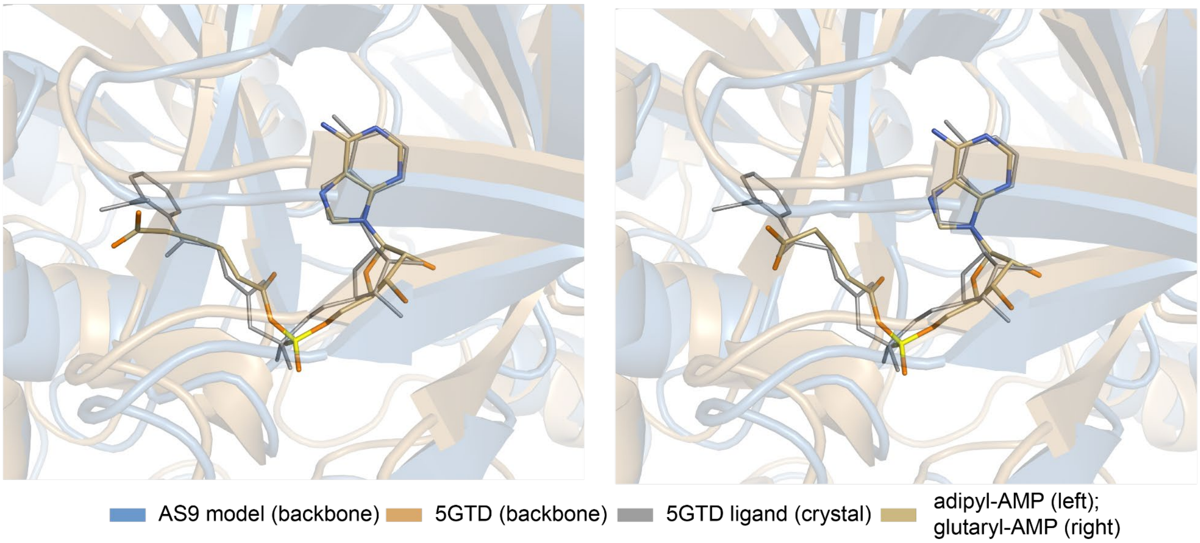


**Figure S9. Structural comparison of two modeled acyl-adenylate intermediates of AS9 WT with an X-ray co-crystal structure of MenE.** Superposition of AS9 WT–adipyl-AMP model (left) and AS9 WT–glutaryl-AMP model (right) onto an X-ray co-crystal structure of MenE with the acyl-adenylate intermediate OSB-AMP (PDB ID: 5GTD).[7] The superposition was performed using protein Cα atoms only; ligands were not used to determine the fit.

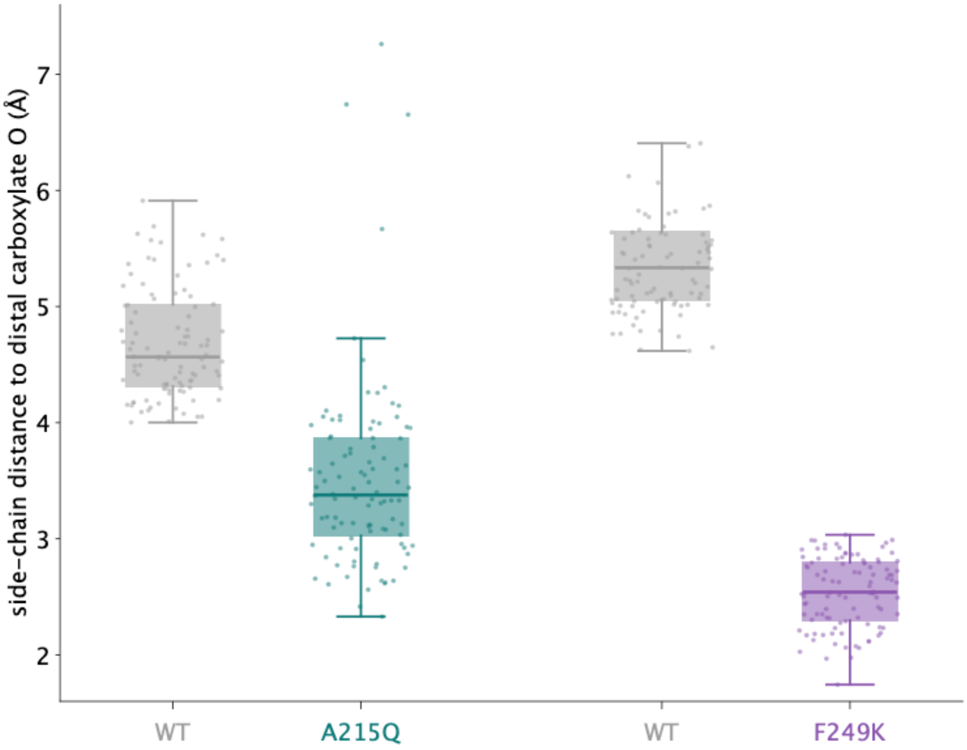


**Figure S10. Proximity of residue side chains to the substrate distal carboxylate across 100 unconstrained cofolding models per variant.** WT is shown in grey, A215Q in teal, and F249K in purple. Distances were measured from the distal carboxylate oxygen to the nearest non-backbone side-chain atom for WT, Gln215 NE2 or OE1 for A215Q, and Lys249 NZ for F249K. Boxes indicate the median and interquartile range (IQR), and whiskers extend to the most extreme point within 1.5×IQR of the box. Individual points represent single models and are jittered horizontally for visibility. Relative to WT, Gln215 in A215Q forms a hydrogen bond with the distal carboxylate, whereas Lys249 in F249K forms a salt bridge.

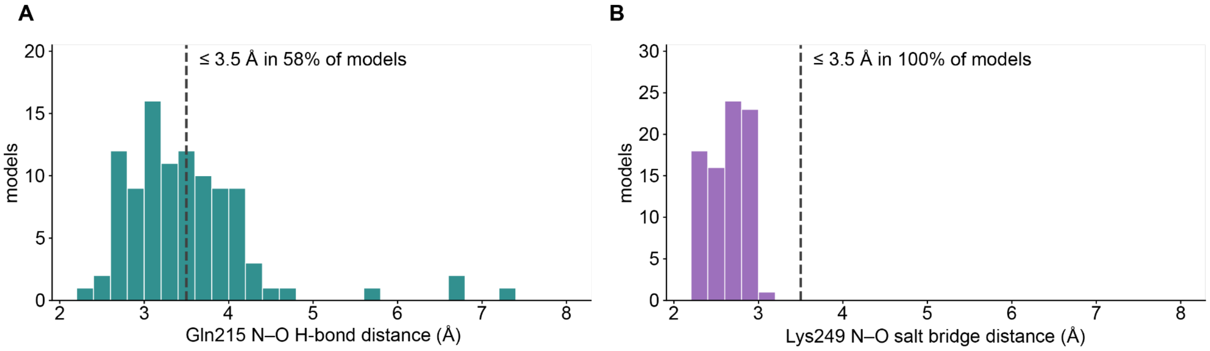


**Figure S11. Ensemble analysis of mutation-specific contacts in modeled pre-adenylation states.** A) Distribution of the Gln215 N–O distance to the terminal carboxylate of adipate across 100 unconstrained Boltz-2 models of the A215Q variant. B) Distribution of the Lys249 N–O distance to the terminal carboxylate of glutarate across 100 unconstrained Boltz-2 models of the F249K variant.

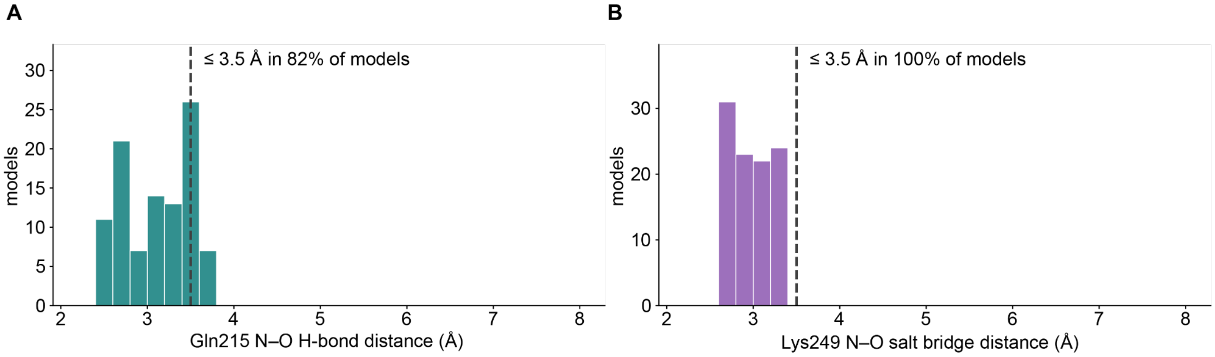


**Figure S12. Ensemble analysis of mutation-specific contacts in modeled acyl-adenylate states.** A) Distribution of the Gln215 N–O distance to adipyl-AMP across 99 Boltz-2 models of the A215Q variant. B) Distribution of the Lys249 N–O distance to glutaryl-AMP across 100 Boltz-2 models of the F249K variant.

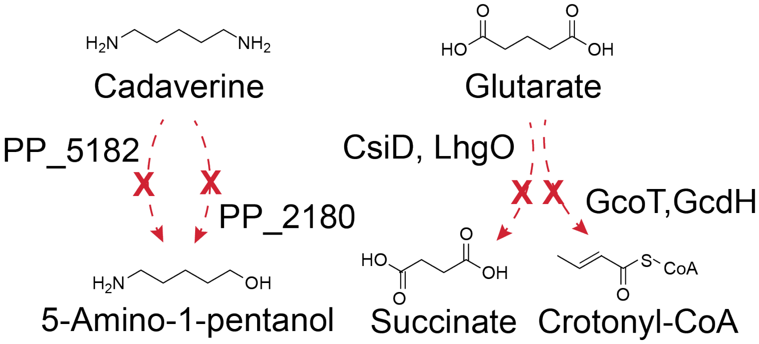


**Figure S13. Native cadaverine and glutarate catabolic pathways in *Pseudomonas putida* KT2440.** Cadaverine catabolism is mediated by the transaminases PP_5182 and PP_2180,[8] while glutarate catabolism proceeds through the CsiD/LhgO glutarate hydroxylation pathway[9] and the GcoT/GcdH glutaryl-CoA dehydrogenation pathway.[10] Red crosses indicate the deletions to prevent catabolism of cadaverine and glutarate.

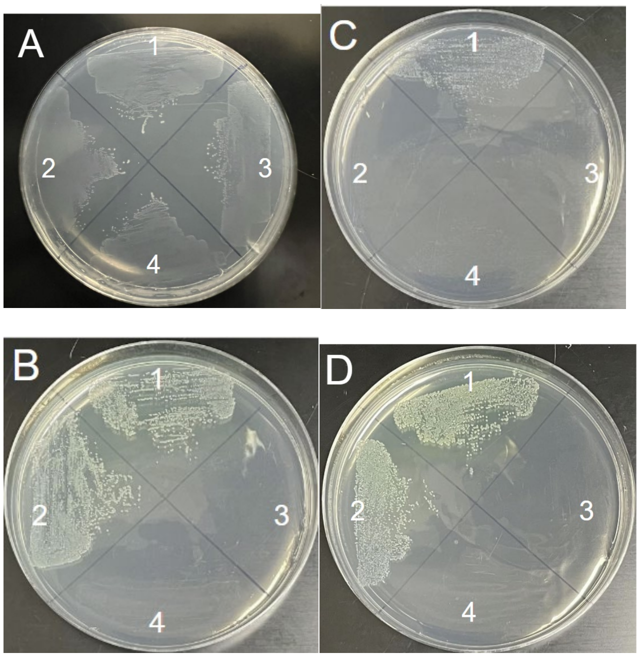


**Figure S14. Engineered P. putida strains on M9-NG plates supplemented with monomers of PA55 diad.** Engineered P. putida cells were plated on M9-NG plates supplemented with either (A) 10mM glucose, (B) 10mM glutarate, (C) 5mM cadaverine, or (D) 10mM glutarate and 5mM cadaverine. *For each figure:* (1) P. putida AG5577. (2) P. putida JMP68. (3) P. putida JMP69. (4) P. putida JMP72

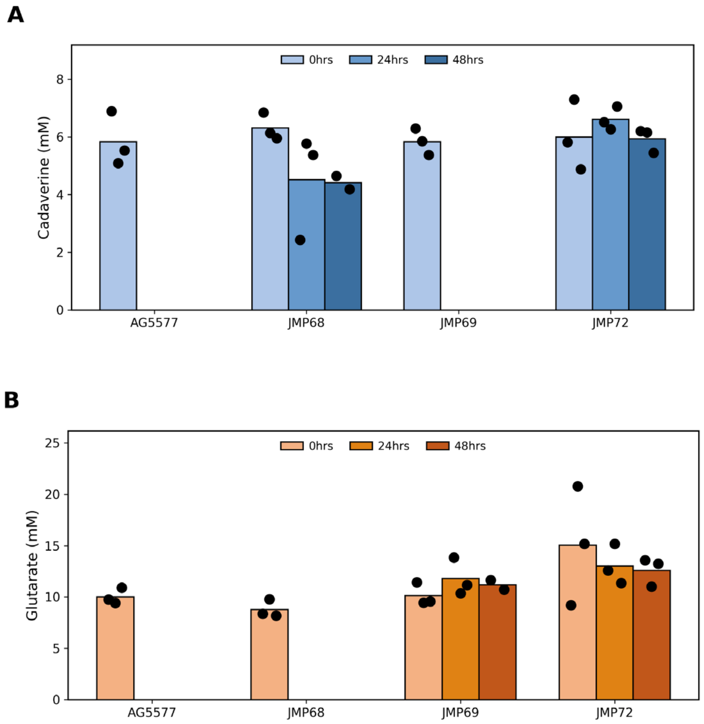


**Figure S15. Monad incubation with engineered *P. putida* strains.** Live *P. putida* cells were grown overnight in M9-G media, then washed three times with an equal volume of M9-NG. Washed cells were then resuspended in an equal volume of M9-NG media supplemented with **A)** 9.8 mM (1g/L) cadaverine or **B)** 7.6 mM (1g/L) glutarate, and 27.7 mM (5g/L) glucose in a 300uL reaction. Cells were incubated at 30°C for 48h with shaking at 200 rpm. At 0h, 24h, and 48h, 20uL of the reaction was quenched by adding 20 μL methanol. The samples were centrifuged at 4,000 rpm for 10 min, and the supernatant was subjected to MS analysis to determine the formation of PA55 diad. $N \geq 2$ .

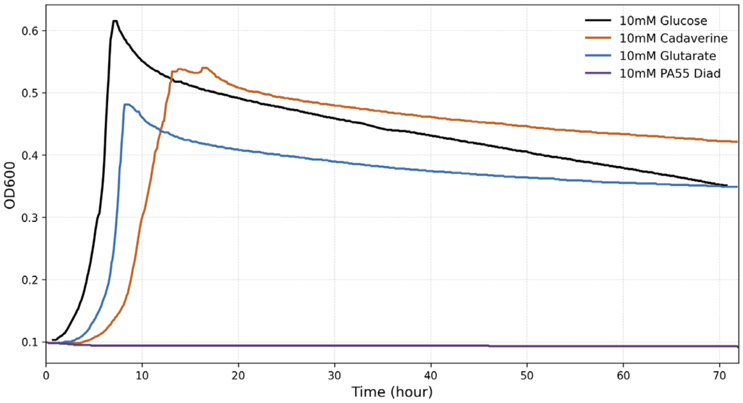


**Figure. S16. OD600 readings from *P. putida* cells incubated with PA55 diad and its monomers.** Live *P. putida* cells were grown overnight in M9-NG media supplemented with different carbon sources (compounds listed in brackets), then washed three times with an equal volume of M9-NG. Washed cells were then resuspended in M9-NG media supplemented with 10mM of a specified substrate in a 300uL reaction. Cells were incubated at 30°C for 72h with shaking at 200 rpm. N=3.

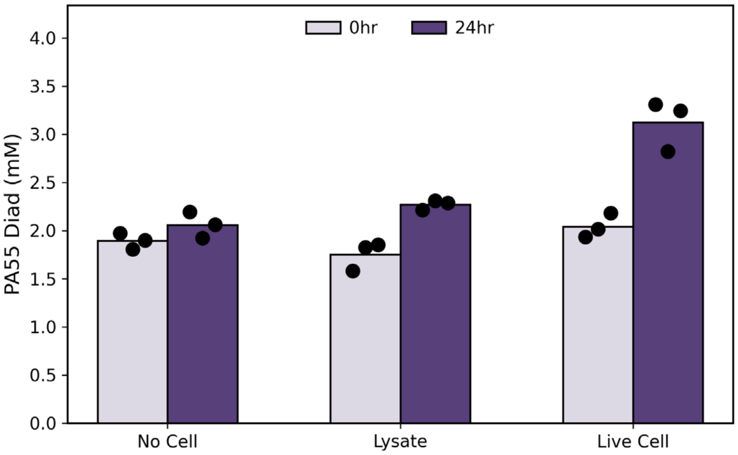


**Figure S17. PA55 diad incubation with live *P. putida* cells and lysates.** Reactions were carried at 100uL containing 2.3mM (0.5g/L) PA55 diad and 50uL of either live *P. putida* cells or *P. putida* cell lysates. *P. putida* lysates were prepared as described previously.[11] Live *P. putida* cells were grown overnight in M9-G media, then washed three times with an equal volume of S30 buffer, then resuspended with an equal volume of S30 buffer.

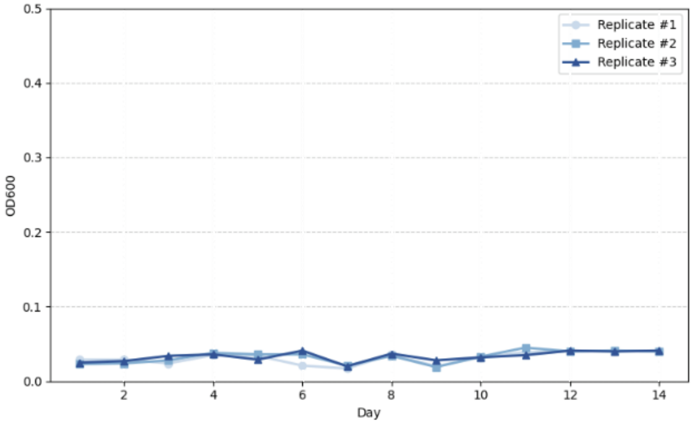


**Figure S18. Adaptive laboratory experiment (ALE) with live *P. putida* AG5577 cells and PA55 diad.** Live *P. putida* AG5577 cells were incubated in 3 mL M9-NG media supplemented with 0.8 g/L PA55 diad, 0.1 g/L cadaverine, and 0.1 g/L glutarate at 30°C with shaking at 250 RPM. Every 24 hours for 14 days, the OD600 of the sample was measured, and the culture was then diluted 128-fold with fresh media to a total volume of 3 mL.
